# DNA methylation landscape during tail regeneration in the garden slug *Deroceras laeve*

**DOI:** 10.64898/2026.12.09.772690

**Authors:** Rafael Lopez Tellez, Wilbert Gutiérrez-Sarmiento, Minerva S. Trejo Arellano, Diego Alfredo Brito Domínguez, Javan Okendo, Shawn M. Burgess, Alfredo Varela Echavarría, Jerónimo R. Miranda Rodríguez

## Abstract

DNA methylation shapes cell identity during vertebrate development and regeneration, however its role in invertebrates is largely uncharacterized, particularly in Mollusca, a phylum with high regeneration capacity. We profiled the methylome of intact and regenerating tails of the slug *Deroceras laeve* by whole genome bisulfite sequencing, compared it with gene expression, and examined body wall methylation with PacBio long reads. It is remarkable that even in the absence of the DNMT3 gene, the *de novo* methyltransferase, *D. laeve* remodels its epigenome at thousands of positions enriched in exons and promoters, with more gains than losses. These changes do not track with the expression changes of individual genes but are enriched in members of coexpression modules for cilia, signaling and melanin metabolism, suggesting a possible influx of hemocytes. The few CpG-rich promoters lie upstream of developmental regulators, TFAP-2 binding motifs which remain unmethylated after amputation. This study constitutes a first step in understanding the plasticity of cell identity and epigenomics in molluscs, a highly regenerative phylum.

## Introduction

Methylation at the C5 position of cytosines in CpG dinucleotides (5-methylcytosine, 5mC) is among the most ancient and widely distributed epigenetic modifications in eukaryotes [1, 2]. In mammals, roughly 70 to 80% of CpG dinucleotides are methylated, and the resulting patterns are integral to cell identity, silencing of transposable elements, inactivation of the X chromosome, and genomic imprinting [3]. The deposition of 5mC is catalyzed by DNA methyltransferases (DNMTs): the DNMT3 family catalyzes *de novo* methylation [4], while DNMT1, with its targeting factor UHRF1, copies the marks onto newly synthesized DNA during replication [5, 6]. Methylation marks are read by methyl-CpG binding domain (MBD) proteins [7, 8] and erased by ten-eleven translocation (TET) dioxygenases through iterative oxidation of 5mC [9, 10]. Their distribution across promoters, gene bodies, transposable elements (TEs), and transcription factor (TF) binding motifs [11] shapes transcription and, thereby, cell state and identity [12]. The CpG dinucleotide is depleted from methylated genomes by spontaneous deamination of 5mC to thymine over evolutionary time [13]. In vertebrates, this depletion is interrupted in CpG islands (CGIs), regions of elevated CpG density and G+C content [14], which are generally protected from methylation and associated with active promoters [15, 16]. Deposition of 5mC in promoters within CGIs hinders the binding of TFs and RNA polymerase, and transcription is inhibited [17, 18]. In promoters with intermediate CpG content, the effect is more nuanced, as methylation can repel or attract specific TFs in their motifs [11, 19].

In contrast, in most invertebrate genomes, 5mC is sparse and concentrated in the gene bodies of constitutively and highly transcribed genes, while promoters and intergenic regions remain largely unmethylated, and TE methylation varies between lineages [1, 2, 20, 21]. This mosaic architecture appears to be the ancestral animal state, while promoter hypermethylation and genome-wide methylation are vertebrate derived features that have also arisen convergently in a sponge lineage [22, 23]. In parallel, the DNMT machinery has been repeatedly and independently reduced or lost across animal lineages [24, 25]. Molluscan methylomes, in particular, conform to the mosaic pattern, with roughly 10 to 20% mCG concentrated in gene bodies [21, 26, 27].

The capacity to regenerate lost body parts is unevenly distributed throughout the animal tree. Planarians rebuild an entire animal from small fragments using neoblasts, adult pluripotent stem cells that supply a proliferative blastema [28, 29]; cnidarians achieve comparable regeneration through pluripotent, germline competent i-cells [30]; annelids regrow posterior segments from a blastema assembled by dedifferentiation of local tissue together with lineage restricted progenitors [31, 32]; and the axolotl regenerates limbs from mature cells that dedifferentiate into lineage restricted progenitors retaining positional memory [33, 34]. The 5mC mark is involved in regulating several of these programs. In zebrafish, fin blastema cells transiently demethylate during dedifferentiation, and the enhancers that drive regeneration are hypomethylated before injury [35, 36]. In the regenerating heart, Brg1 partners with Dnmt3ab, silencing the cell cycle inhibitor *cdkn1c* [37]. In the salamander limb, regeneration involves nerve-dependent modulation of DNMT3a [38]. In the annelid *Platynereis dumerilii*, DNMT1 inhibitors impair larval development and posterior regeneration [39]. In the oyster *Crassostrea gigas*, they induce lethal developmental defects [40], and in 175 other invertebrate species, greater regenerative capacity coincides with higher genome-wide CpG methylation [41].

However, the molluscan and flatworm lineages expose the lability of this association. In mollusks, the maintenance of methylation by DNMT1 is broadly conserved, while DNMT3 has been lost independently in numerous gastropods and bivalves [25, 42], raising the question of how methylation is established and remodeled in genomes lacking DNMT3, possibly through the maintenance mechanisms or the residual *de novo* activity of DNMT1 [43]. Planarians have no detectable 5mC and lack canonical methyltransferases, yet they regenerate the whole body; even so, depletion of the methyl binding protein MBD2/3 abolishes regeneration [44], and depletion of the DNMT1 associated protein DMAP1 impairs neoblast differentiation and regeneration [45]. Invertebrate methylomes are also dynamic throughout life, in annelids, the link between gene body methylation and transcription decays progressively during development, and adults undergo age dependent global demethylation [21]. DNA methylation is therefore not universally required for regeneration, nor is it fixed in its machinery, but is one of several epigenetic strategies for managing cellular plasticity.

With roughly 70,000 named living species that span eight main lineages, mollusks are among the most species rich animal phyla, yet their regenerative biology remains poorly characterized [46, 47]. The garden slug *Deroceras laeve* is a cosmopolitan pulmonate that regrows its tail after amputation [48] and has a genome assembled at the chromosome level to support its use as a comparative model for studying regeneration [49].

Here, we ask how the methylome is organized during the early stage of regeneration of slugs. We performed whole genome bisulfite sequencing (WGBS) on the tail of *D. laeve* two days after amputation, at the early blastema stage, together with RNA-seq. We first established in control tails the genome’s CpG composition and methylation toolkit, the distribution of methylation across genomic compartments and its relationship to transcription, the CpG architecture of promoters, and the methylation state of TEs. We then defined differentially methylated positions (DMPs) and regions (DMRs) between control and amputated tails, characterized their target genes by Gene Ontology (GO) and KEGG enrichment, assessed membership in coexpression modules from a multitissue weighted gene coexpression network analysis (WGCNA), and tested the unmethylated and low methylated regions (UMRs and LMRs) that mark candidate regulatory elements for TF motif enrichment.

## Results

### Genome-wide CpG depletion and the presence of methylation machinery orthologs in the *D. laeve* genome

The *D. laeve* genome spans 1.78 Gb across 31 chromosomes [49]. CpG is its most underrepresented dinucleotide with 2.6% of all dinucleotides (Fig. 1A), linked to the classical deamination pattern of methylated eukaryotic genomes [13]. The observed to expected CpG ratio (CpG O/E) throughout the genome, calculated for five mollusks, falls in a narrow range from 0.57 in *D. laeve* to 0.65 in *Aplysia californica* (Fig. 1B). *D. laeve* has the lowest value of the five, below the two other heterobranchs, *Elysia atroviridis* (0.61) and *A. californica* (0.65), which belong to the clade that lacks DNMT3 [25], and below *Octopus bimaculoides* (0.62) and *Pomacea canaliculata* (0.64), which possess DNMT3. The five species also differ in regenerative capacity (Fig. 1B): *D. laeve* regrows its tail as well as many other structures, *E. atroviridis* regenerates the whole body from an autotomized head [50], *P. canaliculata* regenerates a complete camera type eye [51] and *O. bimaculoides* regenerates its arms through a blastema [52], while regeneration in *A. californica* has been studied mainly in neurons [53]. The content of G+C ranges from 36.0% in *Octopus* to 43.6% in *D. laeve*, since CpG O/E is itself G+C-dependent [54], we interpret the five values as a shared depletion. Across genomic regions, promoters and TEs show elevated CpG O/E relative to introns and intergenic regions, while intergenic regions, followed by TEs, have the highest GC content (Fig. 1C,D).

**Figure 1.**
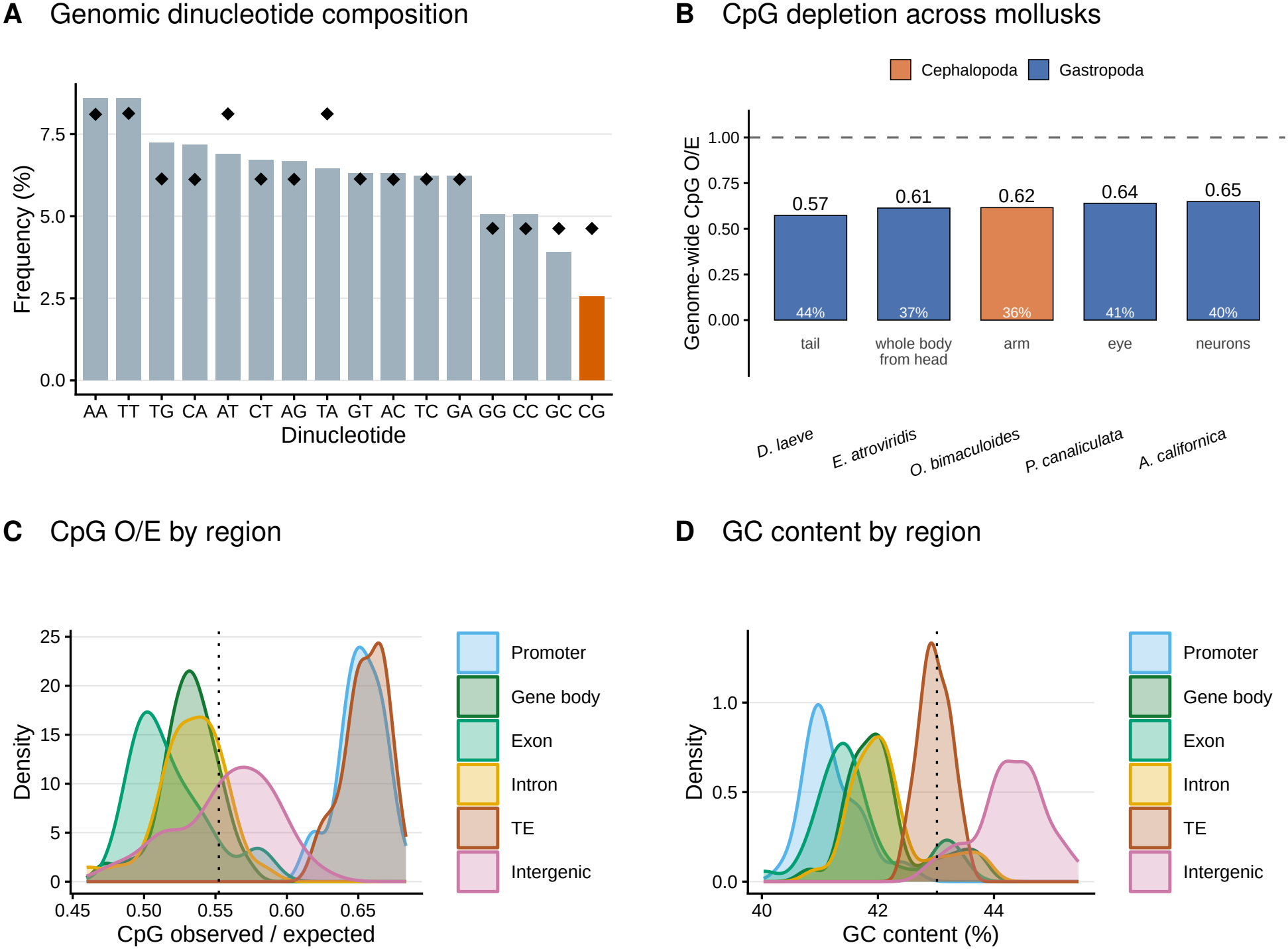
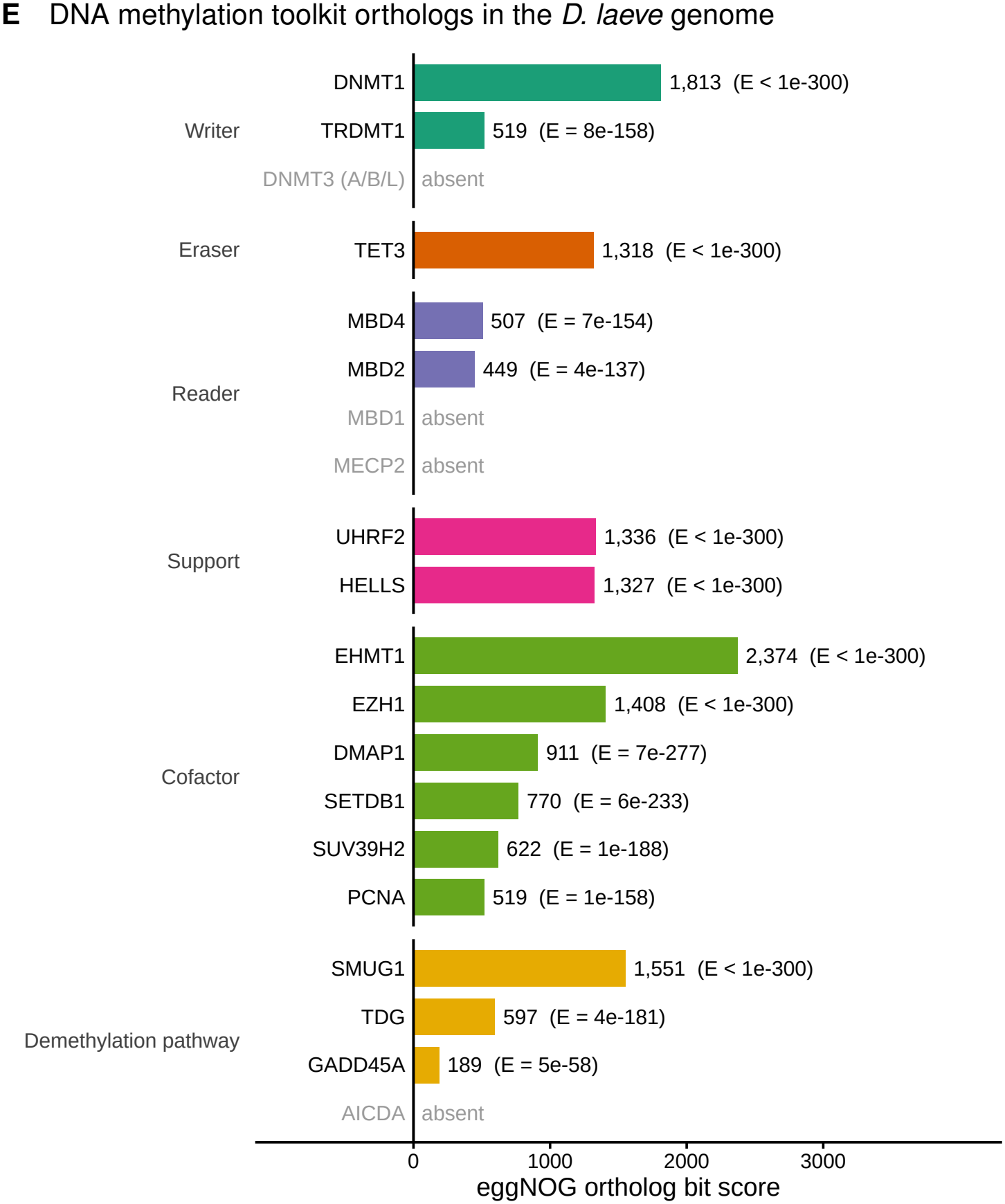
Sequence composition and DNA methylation toolkit of the *D. laeve* genome. (**A**) Genome-wide dinucleotide frequencies (bars, observed; diamonds, expected from the mononucleotide composition); CpG is the most depleted dinucleotide. (**B**) Genome-wide CpG O/E across five mollusks (four gastropods and one cephalopod); all fall well below the value of 1 expected without CpG depletion. The regenerative capacity documented for each species is given under its bar (tail, *D. laeve*; whole body from the head, *E. atroviridis*; eye, *P. canaliculata*; arm, *O. bimaculoides*; neurons, *A. californica*). (**C**) CpG O/E ratio by genomic region and (**D**) GC content by genomic region. In both panels each observation is one chromosome’s value for that region, and the dotted line marks the genome-wide value. **E** DNA methylation toolkit orthologs in the *D. laeve* genome (**E**) Presence of *D. laeve* methylation toolkit orthologs (eggNOG bit score, with the eggNOG E-value of the best hit in parentheses; present at *≥* 60; absent genes in grey). Gene families that are paralog sets only in vertebrates (DNMT3, TET, MBD2/3, UHRF, EHMT, EZH, SUV39H, GADD45) are one row each, labeled with the paralog name eggNOG assigned to the single copy of the gene found in *D. laeve*.

We surveyed the genome for orthologs of the canonical DNA methylation writers, readers, and erasers by profile based homology, calling a gene present at a bit score of at least 60. Families that are paralog sets only in vertebrates (DNMT3A/B/L, TET1/2/3, MBD2/MBD3, UHRF1/UHRF2, EHMT1/EHMT2, EZH1/EZH2, SUV39H1/SUV39H2, GADD45A/B/G) were scored at the family level and the paralog name assigned by eggNOG is reported (Fig. 1E).

DNMT1 is present (bit score 1813), whereas the single hit resembling DNMT3 is a PWWP-domain protein without a catalytic methyltransferase domain, and neither a tBLASTn search of the genome nor a Pfam scan for ADD domains recovered DNMT3 (fig. S1). A single member of the UHRF family, the maintenance partner of DNMT1, is present (bit score 1336) and it retains the SET- and RING-associated (SRA) domain that binds to hemimethylated CpG, together with the tandem of Tudor, PHD, and UBL domains, while DNMT1 retains the RFTS domain through which it is recruited, along with CXXC, BAH, and the catalytic MTase domain (fig. S2). The DNA methylation maintenance machinery is thus present and a dedicated *de novo* methyltransferase is lacking.

A single TET dioxygenase clears the homology threshold (bit score 1318), while a second TET like gene scores 41.9 and was discarded; eggNOG names it TET3 and the assembly annotation TET2, so we report one TET gene. With glycosylase TDG also present, suggesting that active demethylation by oxidation of 5mC and base excision repair is, in principle, possible.

Among methyl-CpG binding proteins, MBD4 and the single MBD2/3 family gene (named MBD2 by eggNOG) are present, while MBD1 and MeCP2, which arose in the vertebrate lineage [55], are absent as expected. The histone methyltransferase partners of DNA methylation are represented by SETDB1 (bit score 770), the SUV39H family (SUV39H2, 622), the EHMT family (EHMT1, 2374) and the EZH family (EZH1, 1408). Hence, of the 20 toolkit genes and families surveyed, DNMT3, MBD1, MeCP2 and the deaminase AICDA, which has been found outside vertebrates only in echinoderms and brachiopods [56], were not found (Fig. 1E).

### Baseline methylation is mosaic and gene body dominated

To measure baseline CpG methylation, which is the average methylation level, we performed whole genome bisulfite sequencing (WGBS) of the posterior tip of the tails of intact slugs and 2 days post-amputation (2 dpa). After alignment to the genome and filtering, we retained 25,439,112 CpG positions distributed in the four sequenced samples (of *∼*45 million CpG sites genome wide). The mean global methylation of CpG (*β*, the percentage of reads reporting the methylated state at a CpG) in the retained positions was 18.1% across samples (range 18.0-18.2%), with no detectable global shift between control and amputated tail (control 18.06%, amputated 18.15%; *n* = 2 pools of 20 animals per condition). An independent PacBio HiFi methylome from body wall tissue of two additional animals [49], which serves as an independent, bisulfite-free measurement of the baseline CpG methylation landscape rather than of the regeneration contrast, called from polymerase kinetics showed a global measurement of 5mC at 18.3% and 18.4% (Fig. 2A). A high correlation in methylation was also detected over the 23,874,276 CpG sites measured by both platforms (Pearson; overall *r* = 0.95; 1 Mb windows *r* = 0.998). In contrast, the mitochondrial scaffold, used as an unmethylated control for bisulfite conversion, is essentially unmethylated on both platforms (mean per sample 0.2-4.2% over the 44 mitochondrial CpGs retained in WGBS, and 5.5-6.2% over 232 CpGs in HiFi, against a genome-wide 18%; fig. S4). This shows the DNA methylation in most parts of the genome to be quite constant and the few differences could be tissue specific since WGBS samples are just the posterior portion of the animal and probably contain more connective tissue than the HiFi body wall samples.

**Figure 2.**
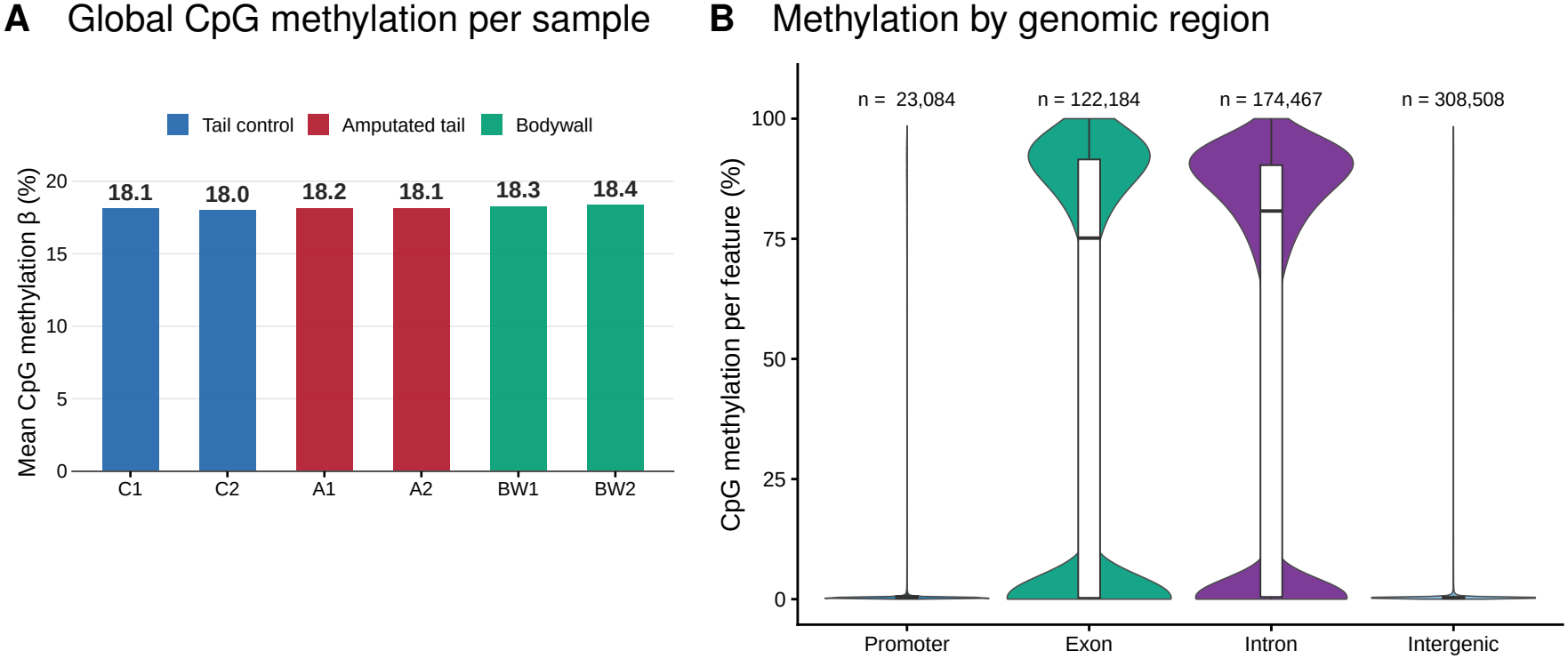
Mean methylation level landscape. (**A**) Mean global CpG methylation for each of the six samples, grouped by condition. Amputated tail and tail control samples were profiled by WGBS, and body wall by PacBio HiFi sequencing. (**B**) Methylation by genomic region in the tail methylome. Each violin is the distribution of per-feature mean *β* (promoters, 2 kb upstream of the TSS; exons; introns; intergenic 2 kb tiles; features with *≥* 3 covered CpGs), with a box plot (median and interquartile range) inside each violin; exons and introns lie above the genome-wide baseline, promoters and intergenic regions below. Kruskal–Wallis test, *H* = 155,255, df = 3, *P <* 10*^−^*^300^; every pairwise Wilcoxon rank-sum test, Benjamini–Hochberg adjusted *P <* 10*^−^*^250^; *n* = 23,084 promoters, 122,184 exons, 174,467 introns and 308,508 intergenic tiles; medians 0.3%, 75%, 81% and 0.3%.

Regarding the distribution of methylation in *D. laeve* it is highly structured along the genome (1 Mb profile across the 31 chromosomes; fig. S3) and differs sharply by genomic feature (Fig. 2B). For instance, mean methylation in exons is 52% (*n* = 1,908,287 CpG sites) and 30% in introns (*n* = 11,562,347 CpG sites), making gene bodies the most methylated compartment, whereas promoters are methylated at only 11% (*n* = 993,009 CpG sites) and intergenic space at 5% (*n* = 11,143,775 CpG sites). This configuration is consistent with findings in other invertebrates, in which methylation is a mosaic in contrast with the high levels of genome-wide methylation of vertebrates [22, 57–60].

### Gene body methylation correlates positively with transcription

To assess whether methylation correlates with gene expression, we compared the bisulfite methylome of the amputated tail with tail RNA-seq, grouping genes into expression deciles by their mean expression across the seven tail libraries (*n* = 4 control, *n* = 3 amputated). The most highly expressed genes have the highest gene body methylation (Fig. 3A; Spearman *ρ* = 0.30, *n* = 19,443, *P <* 10*^−^*^300^): median methylation rises gradually from 0.4% in decile 1 (least expressed) to 79.9% in decile 8, stays at this level in decile 9 (79.8%) and declines slightly in the top decile (74.4%).

**Figure 3.**
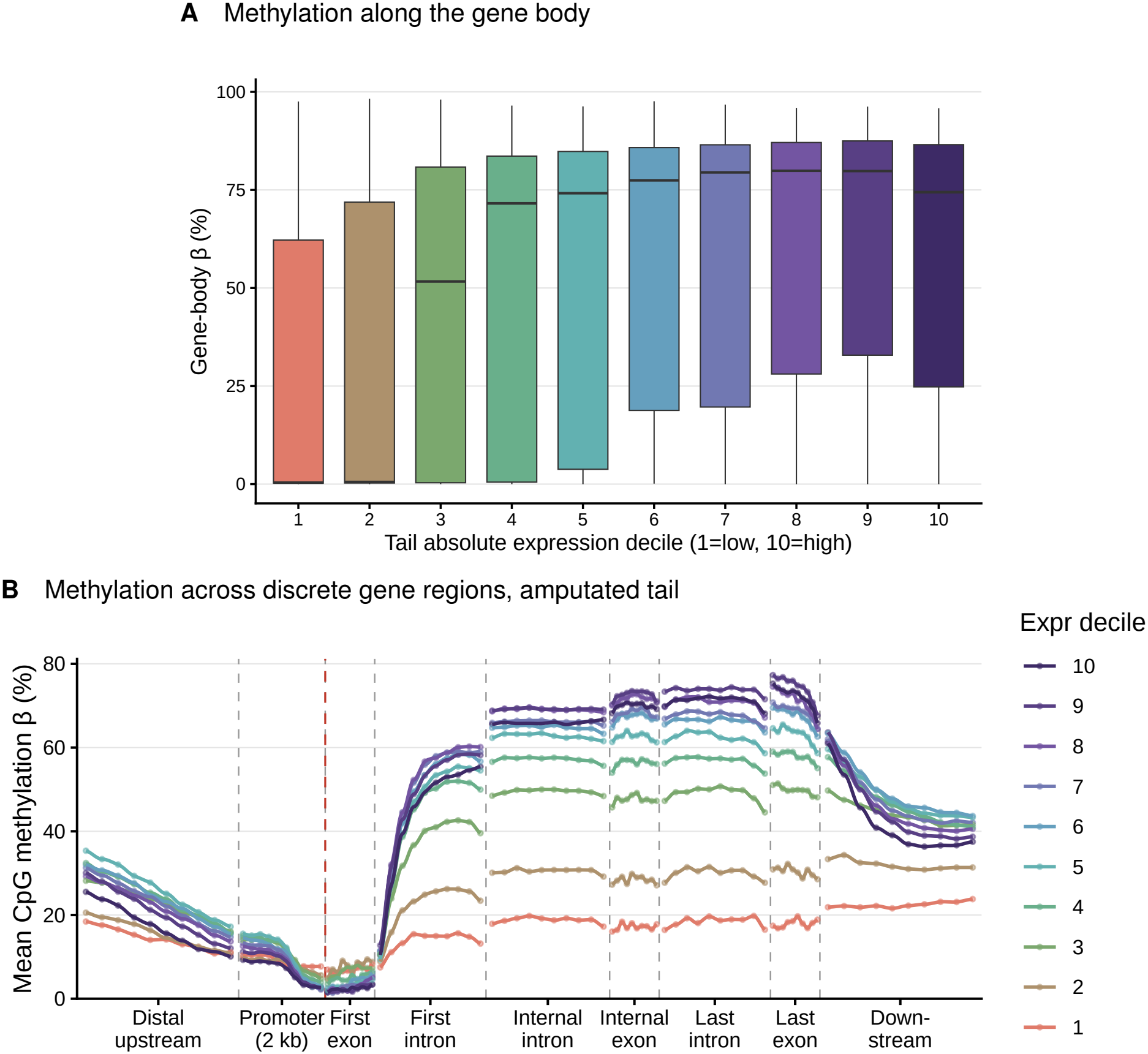
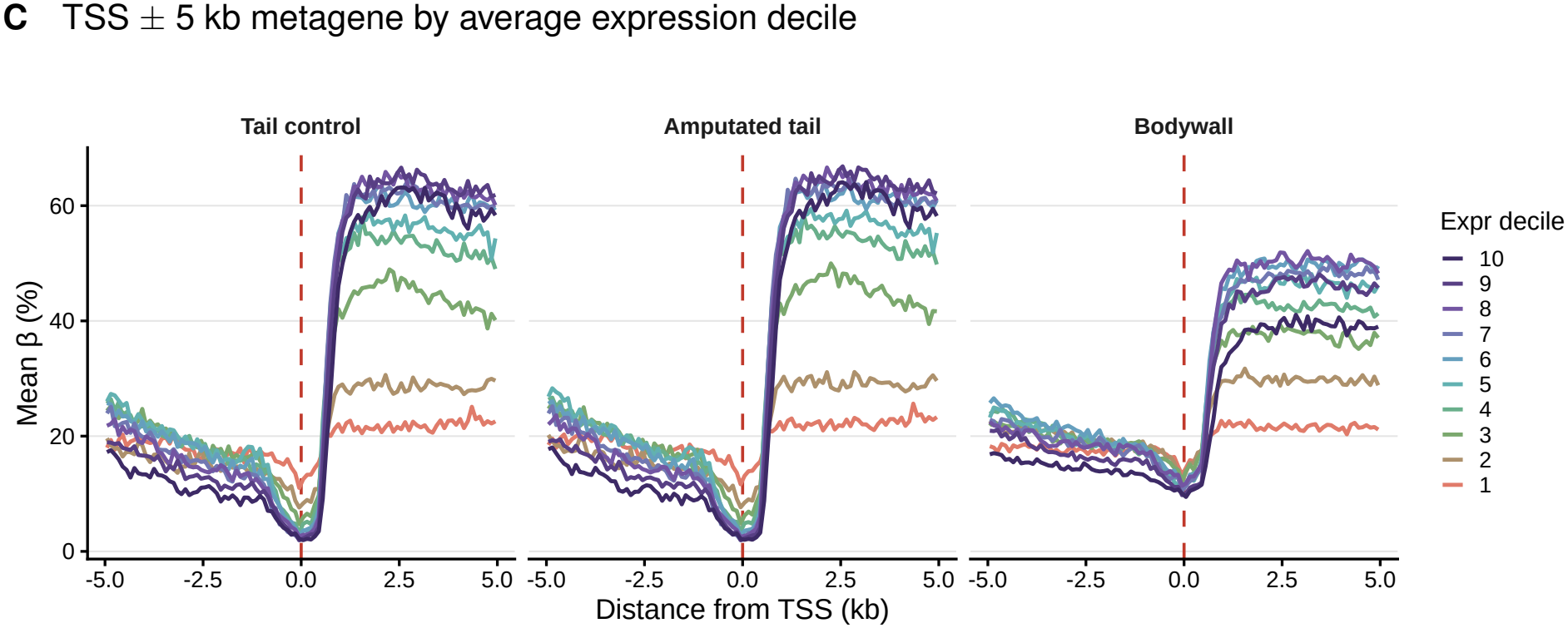
Gene body methylation tracks transcription level. (**A**) Methylation along the gene body versus absolute expression decile of the amputated tail. (**B**) The same deciles resolved by genomic region, restricted to genes with at least three exons in regenerating tail RNA-seq (*n* = 15,593 protein-coding genes with *≥* 3 exons). (**C**) Metagene average methylation around the TSS (*±*5 kb) of genes subdivided by expression decile, plotted on absolute distance and shown separately for tail control, amputated tail and body wall (PacBio HiFi, with expression deciles from body wall RNA-seq libraries).

Across gene regions (Fig. 3B), methylation is lowest at the promoter and first exon and rises into the gene body, where the deciles separate by expression; around the transcription start site (TSS, *±*5 kb; Fig. 3C) this appears as a dip followed by a gain that scales with expression. This relationship is maintained after amputation where tail control shows the same correlation (*ρ* = 0.30). Methylation change across genes is also stable, changing by at most 1.6 percentage points between amputated tail and control in any decile (fig. S6). The PacBio HiFi body wall methylome shows the same architecture, with a less steep scaling with expression (fig. S5).

High methylation calls are not bisulfite artifacts: all 4,230,375 CpGs with *β ≥* 80% have more methylated reads than expected from incomplete conversion (one-sided binomial test against the highest per-library non-conversion rate, 0.3%, and against a conservative 1%; Benjamini–Hochberg FDR *<* 0.05; 99.997% are significant in each of the four libraries separately), at a median coverage of 77*×*, and only 2.0% of them lie above the genome-wide 99th percentile of coverage. The lower upper mode of the HiFi methylome (79%, against 100% in WGBS) is largely a platform difference: at the 4,040,956 shared CpGs with *β ≥* 80% in WGBS, HiFi reports a median of 78.5% against 93.8%, and of the 1,002,646 CpGs fully methylated in WGBS (*β ≥* 95% in both conditions) only 22% reach 90% in HiFi, in line with the lower values of kinetics-based calling relative to bisulfite sequencing in the same individuals [61]. The difference does not depend on HiFi coverage (median HiFi *β* of 82% at these CpGs in every coverage bin from 10*×* to *≥* 50*×*), and it is uniform across genes: among 10,634 methylated genes the WGBS *−* HiFi gap (median 12.4 percentage points) is as large in the 5,014 genes expressed at a similar level in tail and body wall (12.8 points) as elsewhere, and tissue differences in expression explain only 1.4% of its gene-to-gene variation (linear regression *R*^2^ = 0.014; Spearman *ρ* = *−*0.03). The lower upper mode therefore reflects the platform rather than the tissue.

### *D. laeve* lacks the canonical CpG island promoter architecture

In vertebrates, CpG islands are promoter regions of both high GC content and high CpG O/E. The CpG O/E distribution of the promoter is bimodal in mammals (reproduced for human promoters in Fig. 4A). *D. laeve* promoters have instead a more complex distribution. To better describe the architecture of protein-coding promoters in the latter, we classified them as high (HCP), intermediate (ICP), or low CpG (LCP) [19] (*n* = 23,216 promoters). The vast majority (92.1%) are ICP, with only 3.96% HCP and 3.94% LCP (Fig. 4B). In particular, the HCP call requires a single 500 bp window that is both CpG O/E-rich (> 0.75) and G+C-rich (> 55%), and is the candidate to have CpG island-like properties, the most prevalent in mammals and the one that allows on/off switching by promoter methylation [15, 19]. Therefore, these promoters are not depleted of CpG compared to human promoters. In fact, the median CpG O/E is lower in human than in slug promoters (0.573 against 0.715; Fig. 4A). However, they are G+C poor, in a genome with 43.6% G+C content. This is why most *D. laeve* promoters are classified as ICP, the class assigned by default to a promoter that is neither HCP nor LCP. The bimodal CpG O/E is itself a vertebrate characteristic, present in distantly related vertebrates and absent in their closest invertebrate outgroups [62], so the absolute thresholds that define it were calibrated on a hypermethylated human genome depleted of CpG [14, 19] and do not transfer to non vertebrate genomes [62].

**Figure 4.**
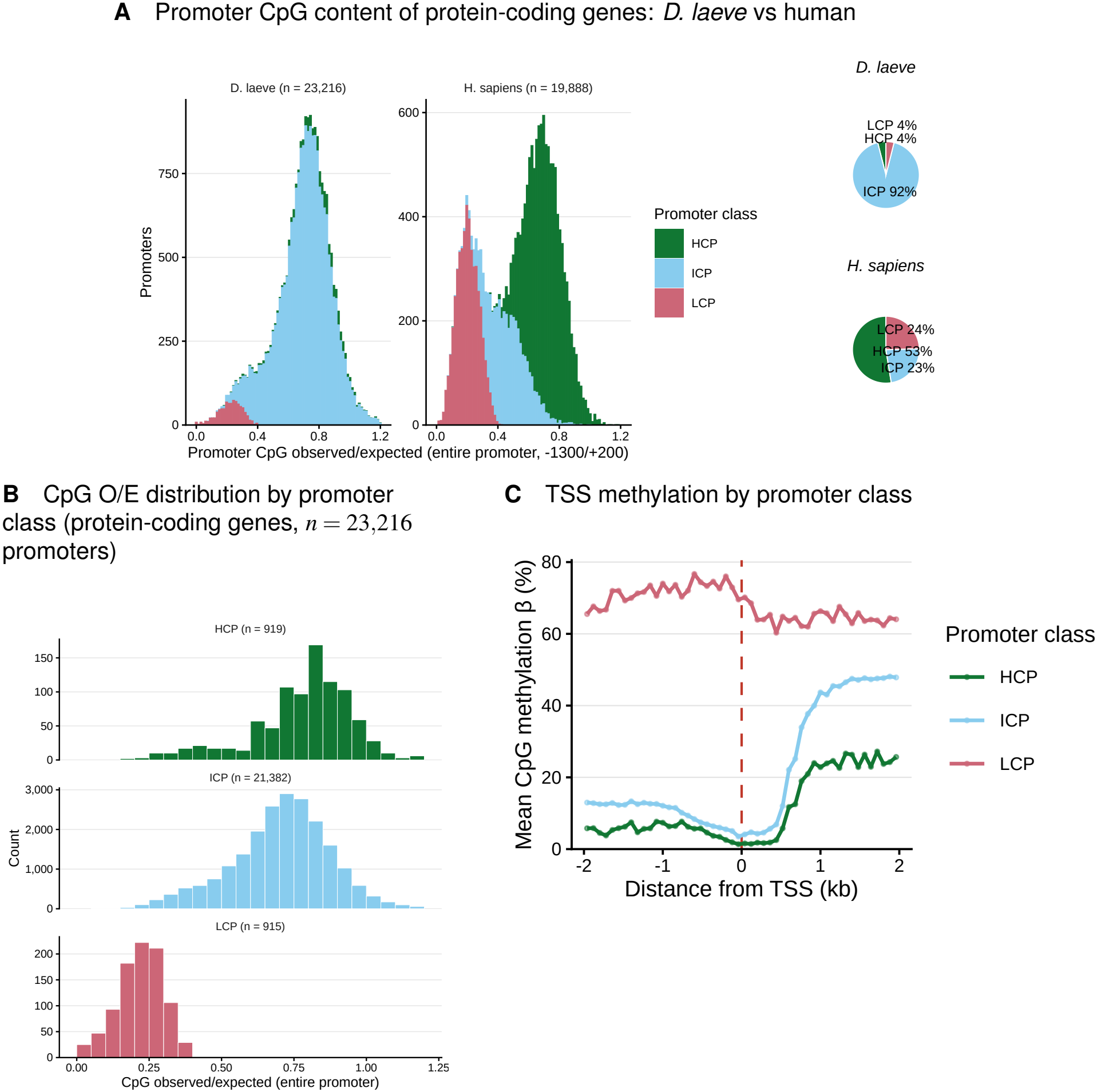
*D. laeve* promoters lack canonical CpG island architecture. (**A**) Whole promoter CpG O/E distribution of protein coding promoters, colored by promoter class, in *D. laeve* and *Homo sapiens*, with the HCP/ICP/LCP proportions of each species shown below. (**B**) Promoter CpG O/E distribution by promoter class in *D. laeve*. (**C**) Metagene methylation by promoter class.

Using the human reference genome as comparison, the protein coding genes promoters showed that most of them were predominantly HCP (*∼*53%) (Fig. 4A), whereas in *D. laeve* promoters are predominantly ICP and lack the CpG island architecture associated with the promoters regulated by methylation in vertebrates.

On the other hand, the three classes differ in percentage of methylation opposite to their CpG content: HCP promoters are the least methylated and LCP the most (Fig. 4C). And in contrast to its positive association with the methylation level along the gene body, promoter methylation effectively does not contain information on gene expression throughout the genome (Spearman *ρ* = *−*0.069, *n* = 18,964 genes, *P* = 1 *×* 10*^−^*^21^). When comparing mean promoter methylation with baseline expression of the corresponding gene within each class, methylation is, at most, weakly and negatively associated with expression in CpG-rich classes (*ρ* = *−*0.022 in HCP, *n* = 674, *P* = 0.57; *ρ* = *−*0.058 in ICP, *n* = 17,691, *P* = 8 *×* 10*^−^*^15^), and positively associated with CpG-poor LCP promoters (*ρ* = +0.195, *n* = 599, *P* = 2 *×* 10*^−^*^6^).

Among expressed protein-coding promoters (table S2 and Data S5), methylated promoters (mean *β >* 0.2) are expressed below those unmethylated in the HCP and ICP classes. At HCP promoters the median normalized expression is 528 versus 106, a 5-fold reduction, in 657 unmethylated and 17 methylated promoters (Mann-Whitney *P* = 0.002, rank biserial 0.44); at ICP promoters the effect is small, 699 versus 410 in 15,428 unmethylated and 2,263 methylated promoters, a 1.7-fold reduction (*P* = 6 *×* 10*^−^*^38^, rank biserial 0.17); and at LCP promoters methylation has no effect, 217 versus 253 in 61 unmethylated and 538 methylated promoters (*P* = 0.18) (fig. S7).

### The CpG rich, CGI-like promoters are enriched with AP-2 motifs and are upstream of developmental genes

We tested protein coding promoters for TF motif enrichment by promoter CpG-enrichment class, scoring the JASPAR2024 CORE motifs whenever *D. laeve* has a homolog of the corresponding TF with a conserved DNA binding domain (564 motifs scored), each class against the other two. The HCP class is dominated by a single signal, the Activator Protein 2 (AP-2) motif, recovered through the TFAP2A matrix (log_2_ enrichment 1.63, FDR *<* 10*^−^*^55^) and the TFAP2B matrix (1.53, FDR *<* 10*^−^*^46^); 399 of the 564 scored motifs reach FDR *<* 0.05 in at least one class, and the heatmap shows the ten strongest (Fig. 5A). The seven AP-2 matrices in the library (three TFAP2A, three TFAP2B and one TFAP2E) all map to the single *D. laeve* AP-2 gene and are read as a single AP-2 signal.

**Figure 5.**
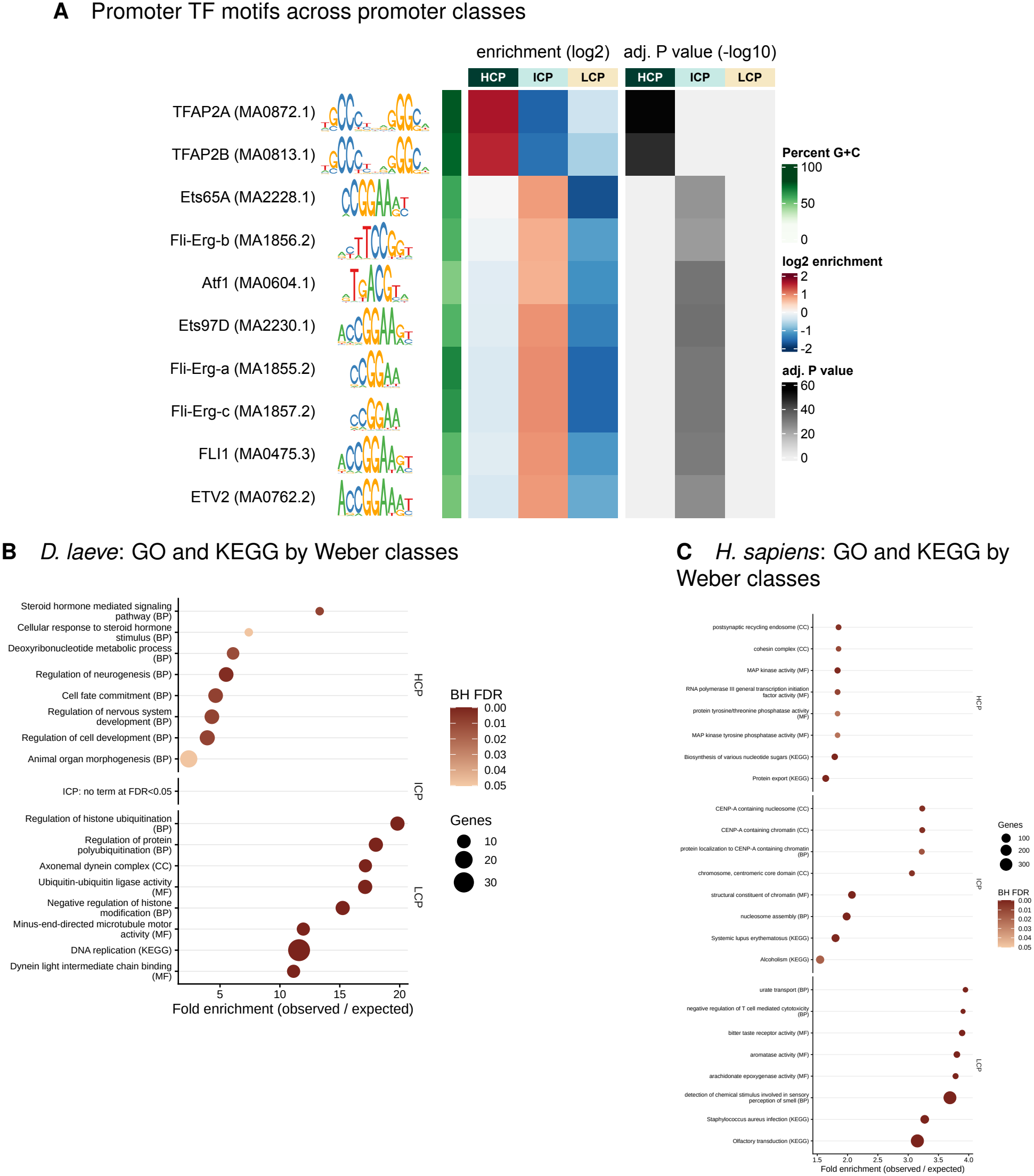
Island like promoters are enriched with AP-2 motif and developmental genes, in *D. laeve*. (**A**) Transcription factor motifs distinguishing promoter Weber classes (HCP, ICP, LCP columns). Color red-blue: log_2_ enrichment; grey scale: BH adjusted *P*; green strip: G+C content of each motif. TFAP2A is the strongest HCP specific motif. (**B**) GO and KEGG overrepresentation among *D. laeve* genes by promoter class (BH FDR *<* 0.05, at least five genes; each label is accompanied by its source ontology; color encodes FDR, point size the gene count). HCP promoter genes are enriched for regulation of neurogenesis, cell fate commitment, steroid hormone signaling and organ morphogenesis. (**C**) The same classification and overrepresentation applied to human GRCh38 protein coding promoters, shown for all three classes; human CGI promoters have a broad signature with many terms; the complete ranked human lists are provided as Data S1.

In a comparison between species, HCP enrichment does not correlate between slug and human (Pearson *r* = 0.07, 95% CI *−*0.05 to 0.18, *P* = 0.25), and the two retained TFAP2A matrices that reach significance in human HCP promoters do so at an order of magnitude smaller (log_2_ 0.13 and 0.11 against 1.63; fig. S8B).

Gene Ontology overrepresentation among *D. laeve* HCP promoter genes includes regulation of neurogenesis (6-fold, FDR = 0.0026) and cell fate commitment (5-fold, FDR = 0.0087), along with neuron differentiation, organ morphogenesis, and steroid hormone mediated signaling (13-fold, FDR = 0.0091; Fig. 5B). The same test in human returns a much broader and far weaker signature (1,392 significant terms, maximum fold 1.85; Fig. 5C), given that HCP is the majority promoter class: the leading terms are generic cellular machinery, postsynaptic recycling endosome and cohesin complex (1.9-fold), MAP kinase and RNA polymerase III initiation factor activities (1.8-fold) and, among KEGG pathways, nucleotide sugar biosynthesis (1.8-fold) and protein export (1.6-fold). The ranked lists for the three human classes are in Data S1. In *D. laeve*, the few CpG island like promoters are thus concentrated on developmental genes or have motifs for the master transcriptional regulators TFAP2A/B.

### Transposable elements are not silenced by methylation

We then tested whether TEs are silenced by methylation in *D. laeve* as in vertebrates by measuring TE methylation of the five annotated repeat classes (LINE, LTR, DNA, RC, SINE) of its genome annotation [49]. TE methylation is low overall on both sequencing platforms, with only a minority of copies appreciably methylated in any class (fig 6 A). The average change in methylation of a TE copy after amputation, although statistically detectable given the number of copies, is negligible in magnitude (mean Δ*β* = 0.1 percentage points over 1,257,919 copies; paired Wilcoxon signed-rank test, *P <* 10*^−^*^15^ in each of the five classes, *n* = 45,049 to 501,716 copies per class; fig. S9). Fig. 6 shows the PacBio HiFi body wall methylome, which quantifies more TE copies than WGBS (1,511,386 against 1,257,919); the WGBS tail panels, including the amputated against control contrast, show the same patterns (fig. S9). However, TEs are differentially methylated according to the genomic region they occupy (Fig. 6B): copies overlapping gene bodies are far more methylated than intergenic copies (mean *β* = 33% vs 13%) because most highly methylated TEs overlap a gene. Of the 300,892 copies with *β >* 50%, 88% are gene-overlapping. The *D. laeve* assembly is repeat rich: about 72% of the genome is covered by interspersed and tandem repeats together, with interspersed repeats alone covering 34 to 38% of the chromosomal sequence [49]. Since gene bodies are the most methylated compartment of the genome (Fig. 2B), TEs that overlap them share that methylation level, and nearly all highly methylated TEs are gene body copies.

**Figure 6.**
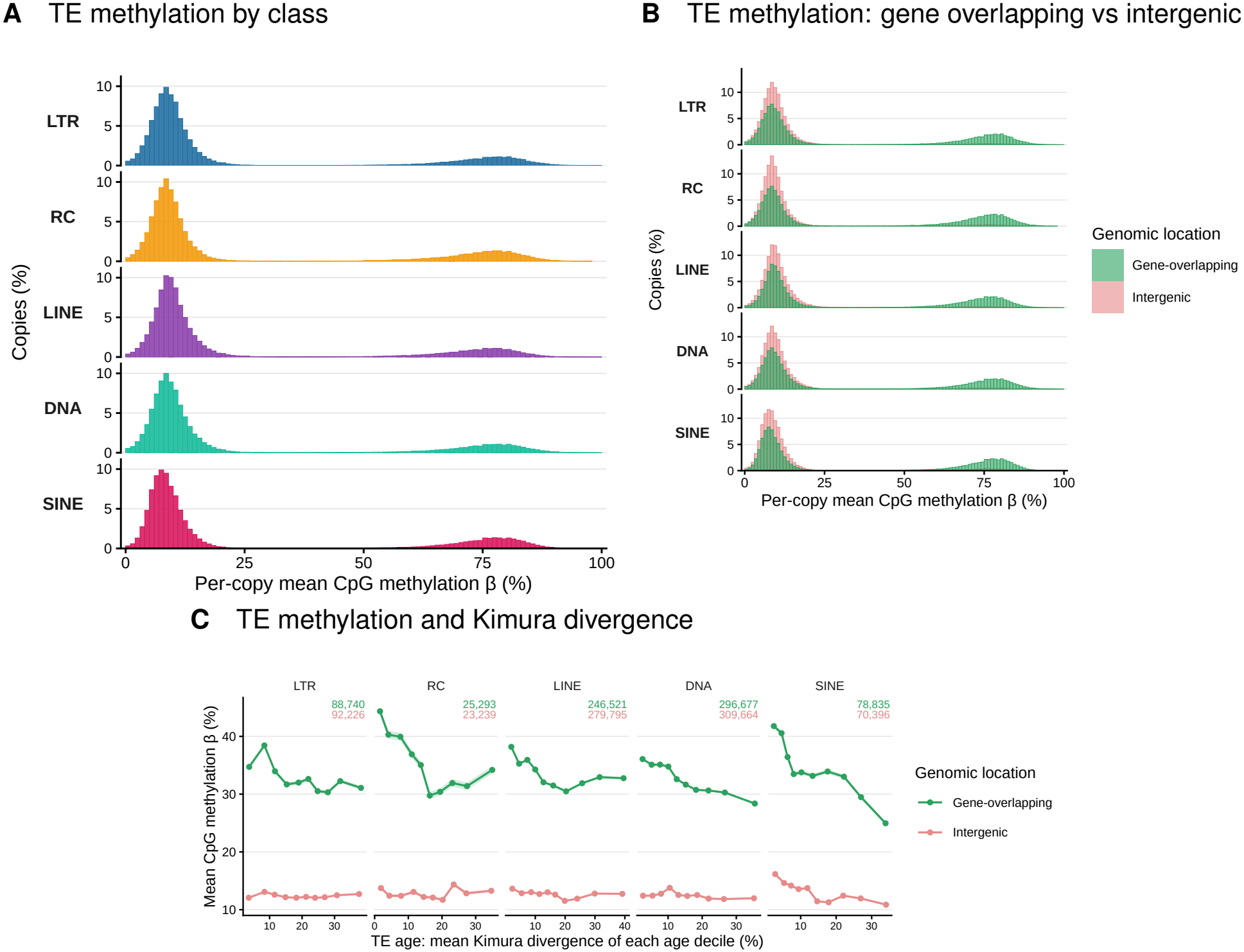
Most transposable elements lack canonical CpG methylation. All three panels are computed on the PacBio HiFi body wall methylome (1,511,386 copies: LINE 526,316; LTR 180,966; DNA 606,341; RC 48,532; SINE 149,231); the corresponding bisulfite tail panels, with the control against amputated tail contrast, are fig. S9. (**A**) Methylation by TE class. The distribution is bimodal: most copies are essentially unmethylated while a minority are heavily methylated. (**B**) Gene-overlapping (*n* = 736,066) vs intergenic (*n* = 775,320) copies: Mann–Whitney *P <* 10*^−^*^300^, rank-biserial *r* = 0.31. Copies with *β >* 50%: 35.8% of gene-overlapping vs 4.8% of intergenic (Fisher’s exact OR = 11.0, 95% CI 10.9–11.1, *P <* 10*^−^*^300^); 88% of the 300,892 copies above that threshold are gene-overlapping. (**C**) TE methylation by age. Copies of each class and location were divided into ten Kimura divergence deciles of equal size; each point is the mean per copy methylation of one decile (shading, *±* s.e.m.).

Since *D. laeve* lacks DNMT3, a TE copy that loses methylation over time has no known *de novo* enzyme to restore it and hence, it might decay with the age of the copy. To test this hypothesis, we used the Kimura divergence of each gene-overlapping and intergenic TE copy from its family consensus as a proxy for TE age. Each resulting set was divided into ten age deciles of equal size, from D1, the youngest, to D10, the oldest (Fig. 6C). Across all copies there is a small negative correlation between per copy methylation and divergence (*ρ* = *−*0.043, Spearman, *n* = 1,511,386, *P <* 10*^−^*^300^). Among gene-overlapping copies, only SINEs lose methylation steadily with age, from a mean *β* of 42% in the youngest decile to 25% in the oldest (rank biserial *r* = *−*0.34, oldest against youngest decile). The other classes are flat or non monotone, and RC copies, after an early fall, rise again in the three oldest deciles. In line with this, the ratio of the youngest to the oldest mean methylation level in gene-overlapping copies is highest for SINE (1.67, against 1.12 to 1.30 for the other classes). Additionally, in intergenic copies there is also a decrease, albeit less pronounced, on SINE methylation with age. The gap between gene-overlapping and intergenic copies (point biserial *r* = 0.39) is larger than any age effect, but age is a variable in gene-overlapping SINE methylation level.

### Amputation induces region specific differential methylation in exons and promoters

Comparing amputated with control tail (*n* = 2 samples per condition), we identified 17,738 differentially methylated positions (DMPs) (Fig. 7A), of which 9,422 gained and 8,316 lost methylation. With the same test we also called 1,457 differentially methylated regions (DMRs) (767 hypermethylated, 690 hypomethylated). Furthermore, most DMPs and DMRs are located in intronic and intergenic space (Fig. 7B), and both are significantly overrepresented in exons (DMP odds ratio (OR) = 2.10; DMR OR = 2.00) and promoters (DMP OR = 1.46; DMR OR = 1.57; Fig. 7C), and within the latter, island like (HCP) promoters are almost unmodified and the few that overlap a DMR are not differentially expressed (DESeq2 adjusted *P ≥* 0.08; table S3 and fig. S10). All significant categories have Benjamini-Hochberg FDR *<* 10*^−^*^4^.

**Figure 7.**
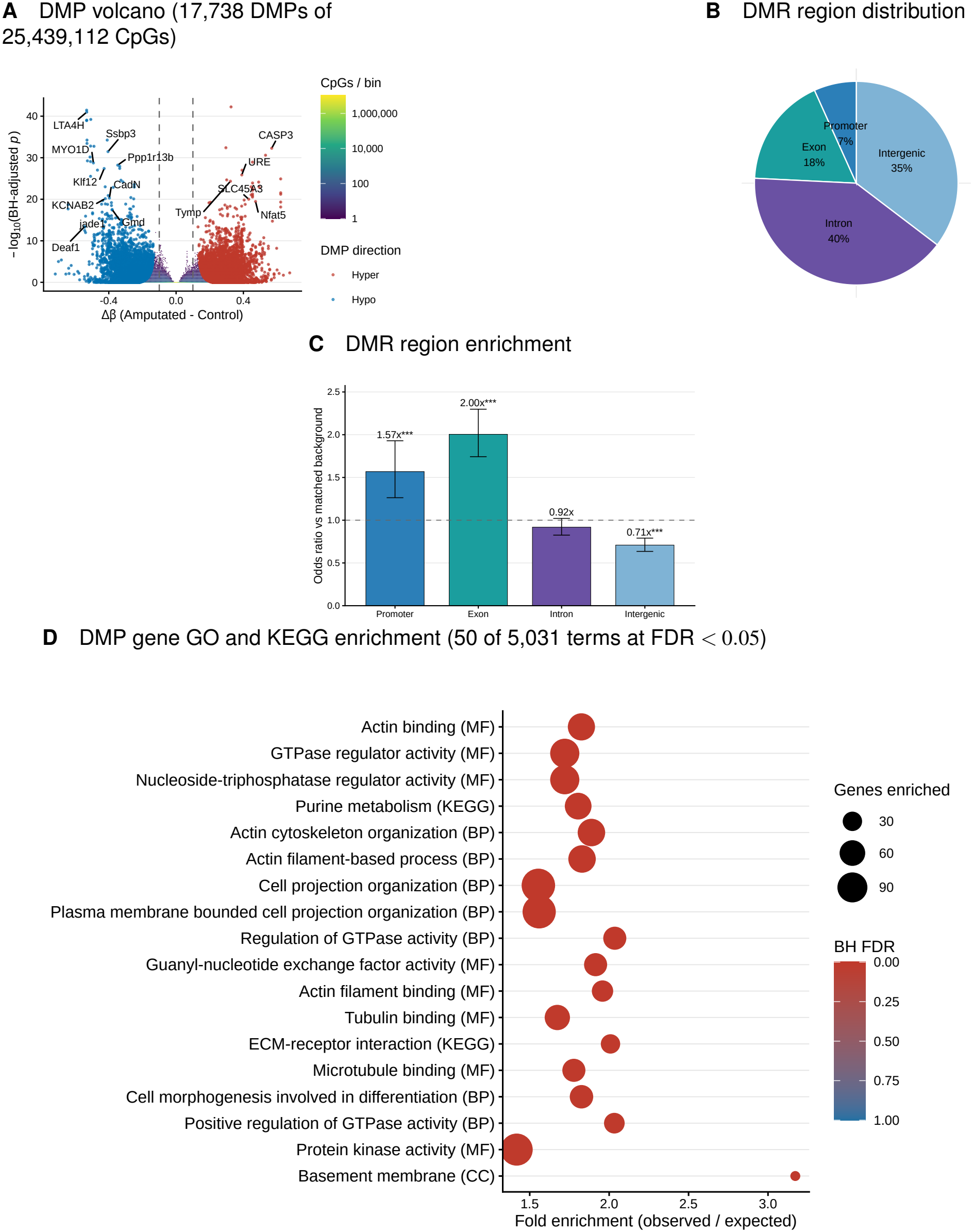
Differential methylation after tail amputation. (**A**) DMP volcano plot (amputated versus control). (**B**) Distribution of DMRs across genomic regions. (**C**) Fisher enrichment of DMRs across genomic regions. (**D**) GO and KEGG enrichment of DMP associated genes.

We assigned each DMP or DMR to a gene when it fell within the gene body or the 2 kb promoter upstream region. Thus, 3,055 genes were assigned at least one DMP and 937 at least one DMR, with 91% of these associated with only one DMR (table S1). Long noncoding RNAs have part of the signal (115 with 521 DMPs; 39 with 48 DMRs), and unannotated genes are hit in proportion to their number (fig. S11A). The genes with the most DMRs are the cytoskeletal linker *Dst* (dystonin), the adhesion receptor *MEGF6*, and an unannotated lncRNA gene (four DMRs each), while those with three are dominated by signaling and trafficking functions (*AKAP13*, *PTPRA*, *Atg10*, *Ssbp3*, *TMX3*, *GUK1*, *KLH2*). The genes with the most DMPs include genes of the same set and some others: the lncRNA gene (73 DMPs), *mlec-b* and *MEGF6* (34 each), *TMX3* (32), *SRL*, and *PTPRA*. The direction of the methylation change is also mixed within genes: *Dst* is near three hypermethylated DMRs and one hypomethylated; *PTPRA* is uniformly hypermethylated, and *GUK1* is uniformly hypomethylated.

Regarding their function, the 3,055 genes with DMPs have 50 ontology terms centered on actin binding (1.8-fold, FDR = 7 *×* 10*^−^*^5^), actin cytoskeleton organization (1.9-fold, FDR = 9 *×* 10*^−^*^5^), actin filament-based process (1.8-fold), actin filament binding (2-fold), regulation of GTPase activity (2-fold, FDR = 6 *×* 10*^−^*^4^), cell projection organization (1.6-fold), tubulin and microtubule binding (1.7 and 1.8-fold) and, among KEGG pathways, purine metabolism (1.8-fold, FDR = 7 *×* 10*^−^*^5^) and ECM receptor interaction (2-fold, FDR = 0.006). Because differentially methylated genes are longer than average, these terms partly reflect gene size and describe which genes have DMPs rather than a program targeted by methylation. The genes with DMRs, which are far fewer, return no term at FDR *<* 0.05 in either direction (minimum FDR 0.20 overall, 0.08 hypermethylated, 0.10 hypomethylated).

Split by direction of change, hypermethylated DMPs give 16 significant terms and hypomethylated 28, sharing only actin cytoskeleton organization and KEGG purine metabolism (Data S3). The hypermethylated list is dominated by biological processes such as cell projection and axon morphogenesis (cell projection organization 1.7-fold, FDR = 0.003; axonogenesis 2-fold and axon development 2-fold, FDR = 0.049). The hypomethylated list consists of cellular components or molecular functions including synapse, presynapse, terminal bouton, transport vesicle membrane, anchoring and cell substrate junctions, the integrin complex, basement membrane and focal adhesion, together with guanyl-nucleotide exchange factor activity (2-fold, FDR = 0.002), GTPase regulator activity, and microtubule, tubulin, and actin binding; its top KEGG pathway, ECM receptor interaction (3-fold, FDR = 0.002), is the most significant KEGG term in either direction. In summary, genes that gain methylation belong to cell projection and axon outgrowth programs; genes that lose it belong to adhesion complexes, synaptic compartments and the cytoskeletal binding machinery.

### Methylation change is decoupled from differential expression

To ask whether differential methylation is related to differential expression, we used the tail RNA-seq of the same experimental design, although different subjects (*n* = 4 control, *n* = 3 2 days after amputation). We kept the genes covered by at least five reads in at least two libraries (19,931 of 25,413 annotated). Of those, 143 are differentially expressed at an adjusted *P* value (*P*_adj_) *<* 0.05 and *|* log_2_ FC*| ≥* 1, a modest and strongly asymmetric response of 114 upregulated genes against only 29 downregulated (fig. S11B). Regeneration at the assessed time point is, therefore, predominantly an induction of transcription rather than repression. Of those 143 differentially expressed genes, only five also have a DMR (*unc-9*, *PDLIM3*, *Mmp16*, *Chrdl2* and one unannotated gene; Fig. 8). In every case the DMR lies in an intron of the gene, and all five genes are upregulated (log_2_FC 1.05 to 1.57); the underlying methylation tracks are shown in fig. S12.

**Figure 8.**
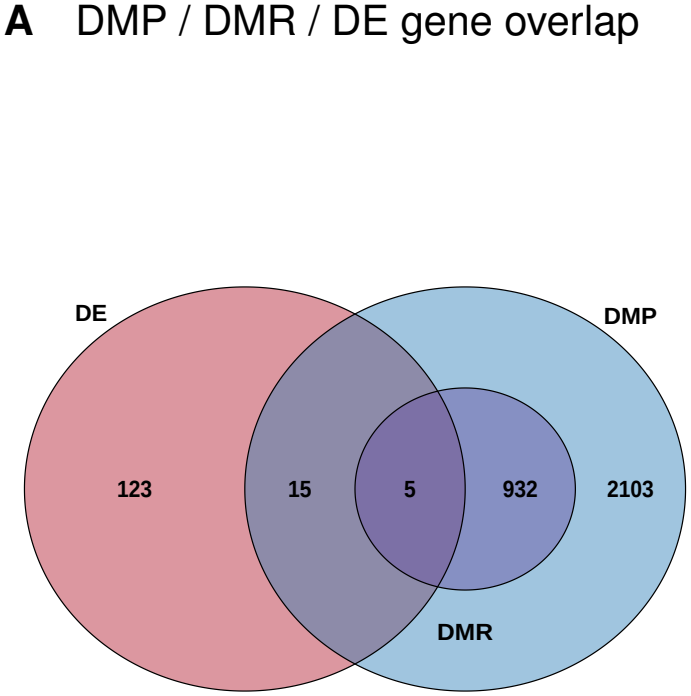
Differential methylation does not mark differential expression. (**A**) Overlap of the DMP, DMR, and DE gene sets.

### Differential methylation is preferentially found in specific coexpression modules

In order to have a more integral view of methylation changes, we built a signed weighted gene coexpression network from a set of 40 RNA-seq libraries of diverse tissues of *D. laeve*. From the network, we grouped genes into modules whose expression correlates in the different tissues sampled. Fourteen modules were generated, ranging in size from 33 to 3,047 genes.

Changes in methylation are markedly not uniform across the network (Fig. 9A). Four modules are enriched in genes associated with DMPs, magenta (OR = 1.89, FDR = 1 *×* 10*^−^*^4^), greenyellow (OR = 1.83, FDR = 0.002), yellow (OR = 1.70, FDR = 3 *×* 10*^−^*^8^) and black (OR = 1.41, FDR = 0.002), and two are depleted, turquoise (OR = 0.82, FDR = 0.006) and brown (OR = 0.56, FDR = 6 *×* 10*^−^*^9^). Stratifying by gene length quintile (Cochran–Mantel–Haenszel test; Data S2), magenta, greenyellow and black remain enriched and brown remains depleted, whereas yellow and turquoise no longer differ from the rest of the network (and pink and red, not significant before stratification, become enriched and depleted, respectively), so part of this module signal reflects the greater length of differentially methylated genes. Among the enriched modules, the black eigengene is higher and the magenta eigengene lower in the amputated tail, whereas greenyellow and yellow do not differ (Fig. 9B; *n* = 4 control and 3 amputated libraries, two-sided Student’s *t*-test, nominal *P* = 0.016, 0.019, 0.069 and 0.63).

**Figure 9.**
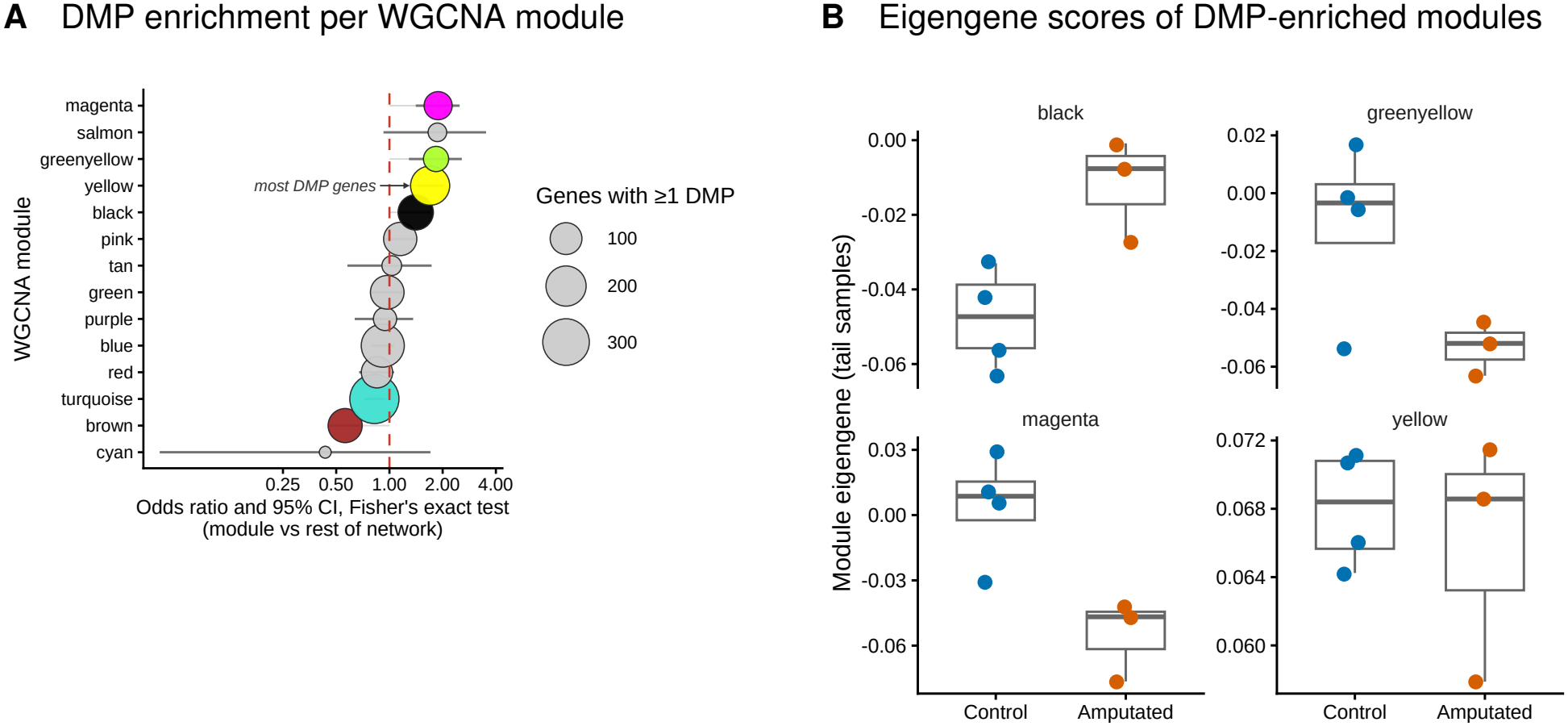
Differential methylation is preferentially found in specific coexpression modules. A module is a cluster of genes whose expression is correlated across the 40 multitissue RNA-seq libraries; WGCNA names each one by a color. (**A**) Module enrichment and depletion for DMP associated genes (Fisher’s exact test odds ratio, module against the rest of the network, Benjamini-Hochberg adjusted; bars are 95% confidence intervals). (**B**) Module eigengene scores (first principal component of each module’s expression) in the control and amputated tail RNA-seq libraries.

Each enriched module was then tested for GO and KEGG enrichment against the rest of the network (fig. S13). Greenyellow is the module with the highest gene enrichment signal, led by cilium movement (Fisher’s exact test, 17-fold observed/expected, FDR = 8 *×* 10*^−^*^18^) and microtubule-based movement (10-fold, FDR = 1 *×* 10*^−^*^17^). Magenta is a module enriched in signaling (1.9-fold), cell communication (1.9-fold), signal transduction (1.9-fold) and nervous system development (3-fold). Yellow is membrane-related with functions such as cell junction (3-fold), synapse (3-fold), plasma membrane protein complex (4-fold), gated channel activity (3-fold), and actin binding (3-fold) by GO, and by KEGG phosphatidylinositol signaling (4-fold) and ECM-receptor interaction (3-fold). Yellow is also the module with the most DMP-containing genes among the four enriched modules (Fig. 9A). The black module is characterized by tyrosine metabolism (8-fold) and melanin biosynthesis from tyrosine (10-fold), by positive regulation of GTPase activity (4-fold), and by degradative KEGG pathways: lysosome (3-fold), endocytosis (2-fold), autophagy (7-fold) and glycosaminoglycan degradation (4-fold). In contrast, the two depleted modules show housekeeping functions: brown is dominated by oxidoreductase activity and small molecule and organic acid metabolism, and turquoise by nucleic acid metabolism and the nuclear and organelle lumen. Therefore, differential methylation during early regeneration is concentrated in signaling, ciliary, membrane, and degradative modules.

### Unmethylated and low methylated regions have distinct transcription factor binding motifs

We segmented all the tail methylomes with MethylSeekR [63], restricted to CpGs with a sequencing depth of coverage of at least 10*×* in all four samples, which yielded 17,824 low-methylation segments (runs of at least three CpGs with smoothed methylation below 50%; no per-CpG methylated/unmethylated call or statistical test is involved, as segments are defined by this threshold), which were partitioned by the number of CpGs they contain (MethylSeekR’s 30 CpG rule, not the previous promoter class used) into two further classes [63, 64], 13,540 CpG-rich unmethylated regions (UMRs) and 4,284 CpG-poor low methylated regions (LMRs). The two classes occupy different genomic compartments (Fig. 10A). The UMRs cover 1,383 Mb, 78% of the assembly, with a median width of 18 kb and are associated with promoters, since 76% overlap a promoter. The LMRs are fewer and smaller, with a median width of 569 bp covering 3.5 Mb and 33% methylation on average, and 69% lie inside genes. In this classification, an LMR is a short, CpG poor dip of intermediate methylation within methylated sequence, mostly gene bodies (Fig. 2B), as defined for LMRs in the mouse methylome [64].

**Figure 10.**
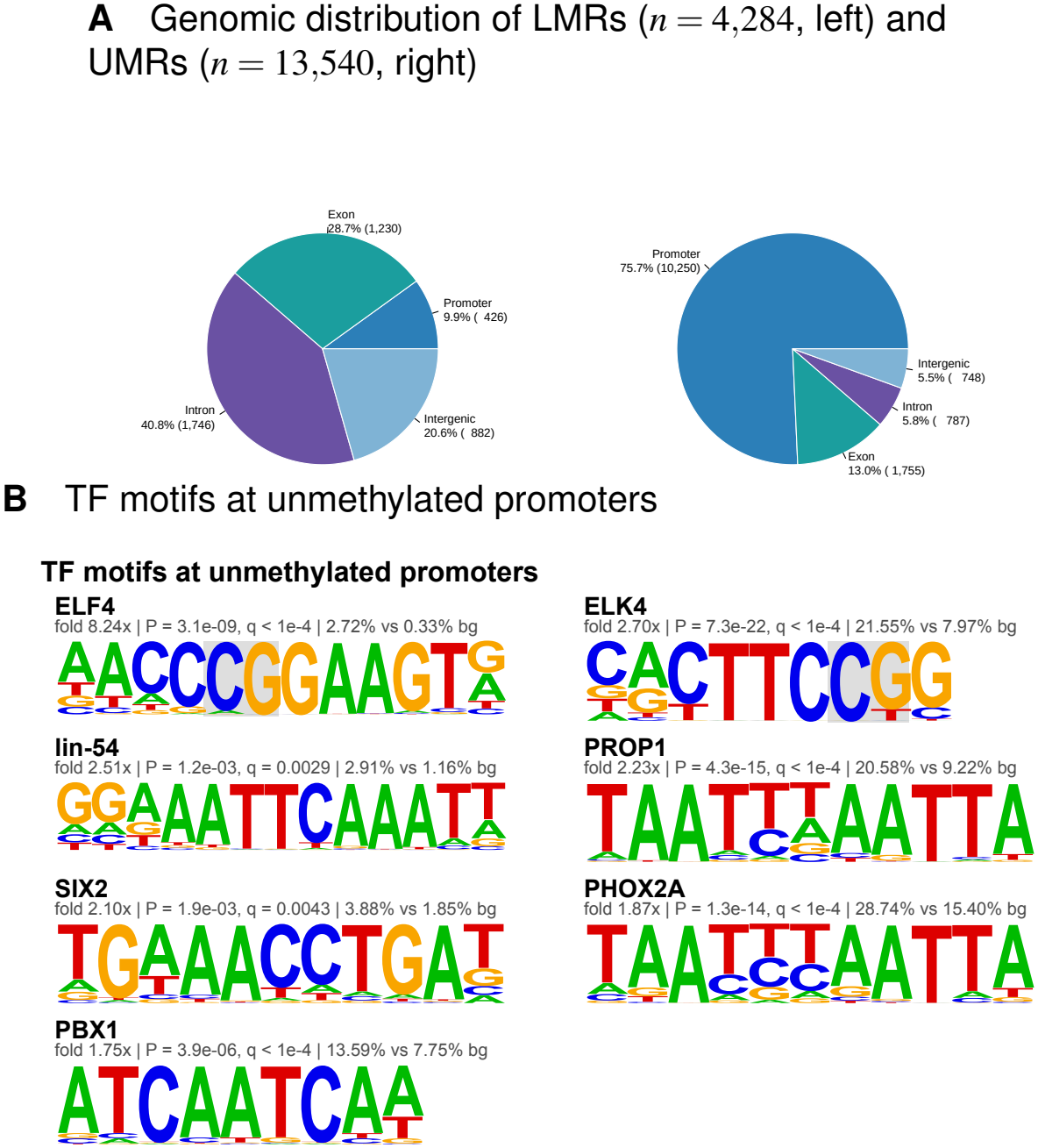
Transcription factor motifs at unmethylated and low methylated regions. (**A**) Distribution of the 4,284 LMRs and 13,540 UMRs across genomic regions. (**B**) Motifs with the highest fold enrichment among the 307 enriched at FDR *<* 0.05 in the 515 UMR promoters (HOMER, CpG matched genomic background, 588 JASPAR2024 motifs), one per consensus family. Grey boxes mark CpG dinucleotides within each consensus, that is, positions at which methylation can block binding.

Out of the 13,540 total UMRs, 515 had at least 80% of their length inside a promoter. We therefore asked which transcription factors (TFs) could be associated with these promoters that are unmethylated in the slug. Scored against a library of 588 TF motifs and compared with a CpG-matched genomic background, 307 were enriched (FDR *<* 0.05).

The most enriched TF binding motifs in unmethylated promoters belong to the ETS family, which accounts for 26 of the 44 motifs enriched at least 1.5-fold: ETV4 (ACCGGAAGT, 3-fold, 21.8% of regions versus 7.3% of background, *P* = 2 *×* 10*^−^*^25^), ELF2 (3.6-fold), ETV3 (3.1-fold), ELK3 (3-fold) and ELK4 (2.7-fold), with the rarer ELF4 site (AACCCGGAAGTR) at 8-fold (2.7% versus 0.3%; Fig. 10A). The remaining enriched motifs are the homeodomain motifs PROP1 (2.2-fold), PHOX2B (2-fold), PHOX2A (1.9-fold), Gsx (1.8-fold), Lhx3 (1.7-fold), Lhx1 (1.6-fold) and Arx (1.5-fold), the SIX and PBC homeobox motifs SIX2 (2.1-fold) and PBX1 (1.8-fold), the forkhead motif Foxl2 (1.5-fold), the bZIP motif ATF2 (1.5-fold), the composite FOXJ2::ELF1 motif (1.6-fold), the paired box motif PAX5 (1.7-fold), and five motifs found in fewer than 3% of the regions, Rarg (10-fold), RARG (7-fold), lin-54 (2.5-fold), pan (2.3-fold) and NR2C2 (1.9-fold). The homeodomain and forkhead motifs are AT-rich, and none of these motifs contains a CpG except pan, PAX5 and ATF2, whose CRE core (TGACGTCA) contains one (Fig. 10A).

## Discussion

### Hypermethylation without DNMT3

A survey of 140 mollusk species across all eight classes reported that Heterobranchia, the clade to which *D. laeve* belongs, lacks DNMT3 while still showing signs of DNA methylation [25] inferred from the CpG O/E distributions of transcriptomes and genomes, without base resolution data. Since we observed that *D. laeve* gains methylation during regeneration despite lacking an ortholog of DNMT3, either another deposition mechanism exists or the gains reflect a change in cell populations, as discussed below. DNMT1 is present and has documented *de novo* activity in some circumstances, such as at transposable elements [43]. Alternative splicing or the participation of an uncharacterized cofactor could extend this activity. Hence, DNMT1 could have converged on *de novo* methyltransferase activity without retaining the DNMT3 specific ADD domain. Furthermore, the methylation machinery of gastropods is itself dynamically regulated. In *Biomphalaria glabrata*, DNMT1 and MBD2/3 expression is tissue-specific and is modulated by interaction with *Schistosoma mansoni* [65]. In *D. laeve* the enzymes may be deployed differentially during regeneration and homeostasis. Another possibility is that the mesenchymal cells that accumulate at the wound surface within two days, and the hemocyte cells that later populate the blastema [48], may possess a different methylome from the resident tissue. Because bulk methylomes are an average of epialleles, hypermethylation can be explained by tissue composition changes where cells without methylation are replaced by cells with methylation in a given cytosine position. This replacement can happen via cell migration or by changes in cell fate. Distinguishing between these possibilities will require targeted functional assays and cell-type-resolved methylomes.

### Transposable element regulation across stages

Our results pose the question of whether gene body DMRs help regulate the TEs they contain and how TE methylation behaves across the full regeneration time course. Methylation may not be the primary route by which this animal controls its transposons. Our results suggest that most TE copies in *D. laeve* display the methylation level of the containing genomic features, such as gene bodies or intergenic regions, with TE evolutionary age as a secondary correlate. PIWI proteins and their associated piRNAs are another important mechanism of TE silencing, both transcriptionally and posttranscriptionally, across animals [66, 67] and are active in the regenerating tissues and somatic stem cell populations of several invertebrates [68, 69]. The *D. laeve* genome contains two PIWI genes, alongside two genes of the AGO clade related to the microRNA and small interfering RNA branch [49]. Both PIWI clade genes are expressed in tail tissue, and piRNAs are detectable in somatic tissues [49], as in other mollusks [70], and might be the main mechanism for TE silencing in gastropods and other spiralians. However, future experiments are needed to test whether *D. laeve* actually mobilizes piRNAs during regeneration and any effects on TE control in this lineage.

### Promoter architecture differences between human and slug

Most human protein-coding genes have CpG island promoters, which are rarely methylated but are stably silenced when they are [15, 19]. *D. laeve* promoters overwhelmingly lack CpG-island characteristics, raising the question of how organisms outside the CGI framework achieve selective, cell type-specific regulation. A partial answer comes from the few promoters with island-like architecture in *D. laeve*, which are predominantly upstream of genes encoding developmental and signaling regulators involved in the regulation of neurogenesis, cell fate commitment, and steroid hormone signaling.

In addition, an AP-2 (TFAP2A) binding motif is heavily overrepresented in this group of promoters in *D. laeve*. AP-2 are ancestral transcription factors that are among the first expressed in the ectoderm, where they specify epidermal fate [71] and, in vertebrates, neural crest [72]. This indicates that an ectodermal regulator is the motif that most strongly marks slug’s island-like promoters, which is consistent with a role of AP-2 in regulating these genes during regeneration. Since these promoters are the least methylated class, they would likely not act as an expression switch. In humans, by comparison, where island promoters are the majority, the corresponding ontology signature is broad and characterized by housekeeping processes. This contrast is partly arithmetic, because fold enrichment cannot exceed about 1.9 for a class that holds half of all promoters. Selective, cell type-specific regulation in *D. laeve* may depend in part on this small, functionally focused set of island-like promoters, along with the distal low methylated regions. Since these promoters are few, an alternative is that most cell type-specific regulation relies on transcription factors whose binding does not depend on CpG island architecture, as in plants and in the many invertebrates whose genomes lack CpG islands [1, 2].

We offer a hypothesis of why the small minority of *D. laeve* promoters that retain CGI-like architecture are upstream of developmental and signaling regulators, and their enrichment as putative AP-2 targets. CpG-rich, unmethylated promoters could be the ancestral configuration for developmental control and germline or pluripotent specific genes across bilaterians; in which case, the same association should appear in invertebrates generally and perhaps also during regeneration. This could be related to regenerative capacity, and consequently, animals that readily rebuild tissue would display CGI-like architecture in smaller and more focused sets of genes compared to those that do not, a possibility that will require additional studies. These predictions might be distinguishable using the growing single-base resolution methylomes of annelids, mollusks, and sponges. The comparisons would establish whether what we describe here is a general invertebrate promoter logic or a feature of animals that regenerate. More broadly, paradigms such as CGI-based promoter switching and methylation-based TE silencing may be contingent on possessing the right molecular toolkit.

### Methylation change and expression change are uncoupled during early stages of regeneration

The level of gene-body methylation explains a substantial amount of the expression differences between genes within a given tissue, whereas the changes in methylation during regeneration explain none of the expression changes, and proximity to a DMR does not make a gene more likely to be differentially expressed. Several features of gene body methylation could explain these findings. First, in invertebrates, gene body methylation marks stably and broadly expressed genes and is associated with lower transcriptional noise or variance [73, 74]. Its removal in mammalian cells and in the cnidarian *Nematostella vectensis*, causes spurious intragenic transcription initiation without changing the level of the host transcript [75, 76]. In agreement with this, environmentally-induced changes in gene body methylation in the coral *Acropora millepora* leave both the level of expression and plasticity unchanged [77]. Second, methylation dynamics are not linear. In aging mouse colon, methylation follows abrupt, stage-like trajectories, and only 173 genes have been observed to change methylation and expression together at two life transitions [78]. In the same vein, the relationship between promoter methylation and expression is best characterized for the CpG island promoters of vertebrates, where methylation silences expression [18]. The DMPs and DMRs reported here are located in exons and gene bodies of a genome in which CpG rich promoters are a small minority, a regulatory context for which no comparable rule has been found. Methylation at these positions can change the binding affinity of TFs for their motifs in both directions [11, 79], and factor binding and methylation may compete for the same sites [80]. Methylation, chromatin context, TF binding affinity, and the regulatory architecture they form together are still unexplored in this and most invertebrate genomes.

### Methylation change is enriched in specific coexpression gene modules

Further structure is discernible across the coexpression network, although it depends partly on gene length. Four of fourteen modules are enriched in genes with differential methylation during regeneration (Fisher’s exact test, FDR *<* 0.01) and two are depleted. Methylation change concentrates in a ciliary and microtubule module, a signaling and nervous system module, a membrane and junction module, and the tyrosine, melanin, and degradative module. Genes with methylation change are depleted in constitutive compartments of oxidative and the metabolism of small molecules and nucleic acids.

Testing differential methylation against a coexpression network has few precedents. Weighted correlation networks were first applied to methylation itself, recovering co-methylation modules that track age across human tissues [81] and, across multiple mammalian species, modules that track life span and body size [82]. In an ant, co-expression and co-methylation modules were built side by side and some coexpression modules were found to be preserved in the methylome, with differentially-methylated genes concentrated in modules associated with caste [83].

This raises the question of why methylation changes depend on coexpression modules. Perhaps coexpressed genes also cluster by similar gene body methylation and CpG density. Consistent with this, in invertebrates, the inducible context-dependent genes are the sparsely methylated ones, while the housekeeping genes are heavily methylated [84]. Thus, constitutively expressed genes that are also highly gene-body methylated do not even enter WGCNA co-expression modules (due to their low variability). If methylation change is detected preferentially where the 5mC level is intermediate (i.e. partially methylated), the module structure of mean methylation level alone would produce an apparent enrichment. The depletion of the two housekeeping modules, oxidative and nucleic acid metabolism, is consistent with this idea since heavily methylated genes have little room to gain and are rarely identified as changing. Another outlook is compositional, as modules defined across tissues frequently correspond to cell types. The four enriched modules suggest the presence of ciliated cells, neurons, epithelial junctions, and pigment cells contributing to the regenerating blastema; a shift in the abundance of those cells at the lesion site would place methylation change into their modules without any gene in them being remodeled. Another possibility is that the modules mark programs whose chromatin is being reorganized as the tissue changes state, in which case the methylation change is an early or lasting trace of a regulatory transition that transcript levels do not yet or no longer show, measured at roughly the same time point (2 dpa). The functional identities themselves, cilia, cell junctions, melanin synthesis, and neural signaling, are the machinery of the tissue that is lost and rebuilt at the wound, which leads one to think of migratory phagocytic hemocytes and a melanization wound response.

There is a constraint in this third possibility. The modules are defined by coexpression across tissues rather than by the regeneration experiment, so their enrichment locates methylation change within the transcriptome’s existing organization and does not imply that the modules respond to amputation. Consistent with that, the eigengenes of black and magenta differ in opposite directions between control and amputated tail, whereas those of greenyellow and yellow do not (Fig. 9B). With these caveats, methylation change is uninformative about any single gene’s transcription, and its partial selectivity across modules is consistent with either network-level remodeling or a shift in cell composition.

A bulk comparison of a 2 dpa tail and control tail lacks enough resolution to discern methylation changes within cells from population changes in mosaic tissues, and the two days after amputation are a developmental period of cell movement. Mesenchymal cells have been observed to accumulate at the wound surface, forming a stratified cell layer over it. By day seven, the blastema contains fibroblastoid cells, hemocyte like cells, and muscle cells [48]. Cell migration and altered cell type proportions are, therefore, an alternative interpretation of the differential methylation. The module level results are consistent with either a coexpression module whose genes gain methylation and may mark a program being remodeled or a cell type arriving at or leaving the wound. Distinguishing the two requires sorted populations or single cell methylomes. This would add to growing evidence of differential DNA methylation between mollusk tissues [85], as well as the finding that tissue-specific genes tend to be hypomethylated in *Nautilus pompilius* [27].

### Unmethylated promoters are enriched in ETS motifs

The regions that are kept unmethylated in the *D. laeve* genome are enriched for ETS binding sequences. At promoter UMRs the enriched motifs include the ETS, homeodomain and forkhead families, and the most enriched of them, the ETS matrices, contain a CpG within the consensus, making them the class of sites that methylation could regulate. Promoter UMRs of the annelids *Owenia fusiformis* and *Capitella teleta* are likewise enriched in ELK3 and other ETS motifs [21]. The finding of a similar pattern in a gastropod suggests it may be a general property of the promoters that invertebrate genomes keep free of methylation.

ETS factors share a winged helix-turn-helix DNA binding domain that recognizes a GGA(A/T) core, and they are among the main nuclear effectors of growth factor signaling: receptor tyrosine kinases activate Ras and ERK, and ERK phosphorylates ETS proteins, activating ternary complex factors such as ELK1 and ELK3 and inactivating repressors such as ERF [86]. This logic predates vertebrates, since in *Drosophila* the ETS proteins Pointed and Yan transduce EGF receptor signaling into cell fate decisions [87]. ETS targets include immediate-early genes such as *FOS* and *EGR1*, matrix metalloproteinases, and other genes of cell migration and invasion, and, at promoters, a large set of housekeeping genes that several family members bind interchangeably [88, 89]. Because the *D. laeve* proteome has 23 Ets-domain loci (fig. S15), the motif cannot be assigned to a single protein and we read the signal at the family level. Proliferation, migration, and matrix remodeling are early demands of a regenerating blastema, and the genes that change methylation are themselves enriched in actin cytoskeleton, GTPase regulation, and ECM-receptor interaction (Fig. 7D). An unmethylated ETS site does not decide whether a gene is expressed; it decides whether the site can be read once signaling activates the factor. If ETS activity during regeneration is governed by phosphorylation rather than by the methylation of its sites, keeping these sites constitutively unmethylated would place the response under the control of signaling, consistent with the uncoupling of the methylation change from the expression change described above.

Taken together, our results indicate that DNA methylation does not act as a gene-by-gene switch during early tail regeneration in *D. laeve*. Methylation is concentrated in the bodies of broadly expressed genes, is sparse at promoters and transposable elements, and its change two days after amputation does not follow the expression change of individual genes. In vertebrates, methylation of CpG island promoters stably silences genes [15, 18]; in the slug, methylation is instead gained at thousands of positions despite the absence of DNMT3, a pattern that may track the arrival of cell populations such as hemocytes rather than the reprogramming of resident cells, a possibility that cell-type-resolved methylomes can test. Meanwhile, the few island-like promoters upstream of developmental regulators remain unmethylated after amputation, keeping these regulatory elements outside the reach of methylation change.

## Materials and Methods

### Study design

The objective was to characterize the DNA methylation landscape of a gastropod during early tail regeneration and to ask whether the methylation change is coupled with the transcriptional change at the same stage. Comparison was made between the tail of control animals (non amputated) and two days post-amputation (dpa), a single early time point that captured the formation of the blastema. Whole genome bisulfite sequencing was performed in two biological replicates (*n* = 2) per condition, and tail RNA-seq on *n* = 4 control and *n* = 3 amputated libraries. No statistical method was used to determine the sample size, no sample was excluded from the methylation analysis, and the experiment was not randomized or blinded, the conditions being defined by the surgical procedure itself.

### Ethics statement

All animals came from our laboratory colony; no specimens were taken from the wild. Gastropods are not included in the Norma Oficial Mexicana NOM-062-ZOO-1999, which regulates the use of animals in research in Mexico and, hence, no institutional animal ethics approval was required. Nevertheless, we adhered to the 3Rs of use of animals in research: replacement was not possible, since regeneration is an organism level process; reduction was addressed by a minimal design which also limits statistical power; refinement was applied in the form of anesthesia in 5% ethanol and humane handling during procedures and euthanasia. *Deroceras laeve* is not listed under any protection status in NOM-059-SEMARNAT-2010, the Convention on International Trade in Endangered Species of Wild Fauna and Flora (CITES), or the International Union for Conservation of Nature’s Red List.

### Animal handling and tissue collection

Adult (4 months old) *D. laeve* of our laboratory colony were kept at 18°C as described [48]. For each biological replicate, the distal 2 mm of the tail was amputated from 20 animals with a clean scalpel in a single swift blow. Animals were previously anesthetized by immersion for 10 minutes in 5% ethanol. The excised tail-tip tissue was pooled and constitutes a control sample (0 dpa). The regenerating amputated tail tip was collected and pooled from the same individuals at 2 dpa, constituting the amputated sample. Samples C2 and A1 derive from the same cohort; C1 and A2 derive from two further independent cohorts processed identically except for DNA extraction (below). Therefore, each condition is represented by two pooled biological replicates (C1, C2 control; A1, A2 amputated).

### Whole genome bisulfite sequencing and alignment

Genomic DNA was extracted from tail tissue of control (unamputated) and amputated animals (*n* = 2 biological replicates per condition; C1, C2 control and A1, A2 amputated). All samples were first extracted with a CTAB protocol; amputated-tail extracts repeatedly failed pre-sequencing quality control, consistent with co-purification of melanin and polysaccharides, and only C1 passed. Fresh cohorts were extracted with the method of Sokolov [90], from which C2, A1 and A2 derive. DNA quality and concentration were assessed by NanoDrop spectrophotometry and provider QC (Novogene, USA); the DNA was spiked with unmethylated lambda DNA as a conversion control, fragmented to 200-400 bp and sequenced on a NovaSeq X Plus in 150 bp paired end mode (61.2-68.8 Gb per library, about 34-39*×* coverage). Quality of reads was assessed with FastQC v0.11.8 and filtered with fastp v0.23.1 (adapter removal; pairs discarded if either mate had more than 10% undetermined bases or more than 50% of bases at quality *≤* 5):

~~~
−−cut_front_window_size=1 −−cut_front_mean_quality=3
−−cut_tail_window_size=1 −−cut_tail_mean_quality=3
−−cut_right_window_size=4 −−cut_right_mean_quality=15
−−length_required=36
−−trim_front1=10
−−trim_front2=10
~~~

Filtering retained 96.5-97.8% of reads per library (Q30 *≥* 92.8%). Bisulfite conversion, estimated by the provider from 3,000,000 clean reads aligned to the lambda genome (GenBank J02459) with Bismark in Bowtie2 mode, was *≥* 99.63% in all libraries. Reads were aligned to the *D. laeve* reference genome (GCA_051403575) with Bismark 0.25.1 (Bowtie 2 v2.5.4), followed by deduplication of aligned read pairs, and per-cytosine methylation was called with the Bismark methylation extractor (v0.25.1), ignoring the first 2 bp of read 2. All downstream analysis was restricted to the 31 assembled chromosomes plus the mitochondrial scaffold (HiC scaffold 1563, 47 kb). CpG reports were strand-collapsed by shifting minus strand cytosines one base pair upstream and summing methylated and unmethylated counts at each CpG. The shared analysis universe was defined as CpGs covered by at least 5 reads in all four samples (25,439,112 CpGs in total, including 44 on the mitochondrial scaffold) and used for every downstream methylation analysis. Global per sample methylation levels (*β*) were calculated as the average of the individual CpG *β* values, so that every CpG counts equally regardless of sequencing depth. All regional values (per region, gene, TE copy, and LMR *β*), were calculated with the standard region level estimator as the total number of methylated reads divided by the total number of reads covering the region’s CpGs. Counts were assembled into an unsmoothed `bsseq` object for differential testing. Analyses were performed in R 4.4.1 (Bioconductor 3.20) with a fixed random seed (20260426), using bsseq 1.42.0, GenomicRanges 1.58.0, rtracklayer 1.66.0, Biostrings 2.74.1 and data.table 1.18.4. Package versions for every step are recorded in the `sessionInfo` file deposited with each analysis batch.

### PacBio HiFi native methylation sequencing

Native DNA modifications were profiled in two PacBio HiFi datasets from the body wall tissue of two adult animals (BW1, BW2), one of them the dataset generated for the genome assembly [49] (Sequel IIe, binding kit 102-194-100, sequencing kit 101-826-100, one SMRT cell movie per animal; 18.0*×* and 18.5*×* mean aligned genome coverage). Circular consensus reads were generated with ccs 8.3.0 (SMRT Link 25.1.0) with kinetics retained; base modifications were called with jasmine (on instrument 5mC pass, version 2.4.0), followed by a joint 5mC/5hmC/6mA recall with version 26.1.3, whose 5mC calls are the call set reported here. Reads were aligned to the full GCA_051403575 assembly with pbmm2 26.2.99 (HIFI preset, coordinate sorted output), and per site pileups were produced with MethBat 1.1.0 at default settings (mapping quality *≥* 1, coverage *≥* 4, 20 bp read edge trimming). MethBat reports 5mC per CpG dyad with strands combined; downstream analyses kept chr1-chr31 plus the mitochondrial scaffold and required coverage of at least 5*×* in both samples. Kinetics-based modification calling depends on the trained model shipped with each caller release, so the tool versions and parameters above define the reported call set; rerunning the identical versions on the same reads reproduces it deterministically. The 5mC channel was validated against WGBS (per CpG Pearson *r* = 0.95 over 23,874,276 shared CpGs).

### Methylation landscape, genomic compartments and platform agreement

The genome-wide profile was calculated as the mean methylation of all retained CpGs in non overlapping 1 Mb windows. Compartment level methylation was computed as the total number of methylated reads divided by the total read coverage over the CpGs of that compartment, so that each compartment mean is weighted by sequencing depth rather than by CpG count. Promoters (2,000 bp upstream of the transcription start sites, TSS), exons and introns (gene bodies minus exons) were each intersected with the CpG set independently, and intergenic CpGs were defined as those falling outside the union of gene bodies and promoters. In consequence, promoters and gene bodies overlap, and the compartment counts sum to slightly more than the shared CpG set. Bisulfite conversion efficiency was estimated from CHH context methylation, essentially absent in invertebrate genomes, as the mean of the four Bismark splitting reports: 0.28% unconverted cytosines (per sample 0.2 to 0.3%). Methylation levels at or below this floor are therefore indistinguishable from unconverted background, which invalidates absolute near-zero values (such as per copy transposable element medians) but not comparisons between classes whose means sit well above it; the floor does not apply to the HiFi methylome, which involves no conversion chemistry. The agreement between the two platforms was assessed on the CpGs measured by both, as a Pearson correlation at single CpG resolution and also on the mean methylation of 1 Mb windows, together with the median difference between platforms across shared windows. The datasets of the two platforms are not technical or biological replicates of one another (different individuals, different tissue: tails vs. body wall), so their agreement is reported as cross platform validation between bisulfite conversion and polymerase kinetics.

### Ortholog mapping of the methylation toolkit

Methylation toolkit orthologs were assigned with eggNOG-mapper 2.1.13 against the proteome from chromosome scaffolds. A gene was called present only when its best eggNOG seed ortholog hit reached the default seed acceptance threshold bit score *≥* 60. Toolkit genes that exist as paralog sets only in vertebrates (DNMT3A/B/L, TET1/2/3, MBD2/MBD3, UHRF1/UHRF2, EHMT1/EHMT2, EZH1/EZH2, SUV39H1/SUV39H2, GADD45A/B/G) were scored as one family each, accepting any member name as a hit, because an invertebrate possesses a single ancestral gene that the mapper names after whichever paralog scores best; the name assigned is reported. The 20 rows of the survey are DNMT1, DNMT3, DNMT2, TET, MBD1, MBD2/3, MBD4, MeCP2, UHRF, HELLS, DMAP1, PCNA, EHMT, EZH, SETDB1, SUV39H, GADD45, AICDA, SMUG1 and TDG. DNMT3 was searched additionally by annotation-free tBLASTn (BLAST+ 2.13.0) with DNMT3A/3B (human) and DNMT3 (oyster, insect) against the chr1-chr31 assembly translated in all six reading frames, with DNMT1/DNMT2/TET3 as positive controls, and by hmmscan/hmmsearch (HMMER 3.4, Pfam-A release 38.2) for the catalytic (PF00145) and DNMT3 specific ADD (PF17980) domains. The only DNMT3 tBLASTn signal mapped to the PWWP domain of an unrelated PWWP2A gene (LOC_00021371); no protein has the ADD domain or a third catalytic methyltransferase.

### UHRF and DNMT1 domain architecture

Because eggNOG recovered a UHRF2 but no UHRF1 ortholog, and cephalopods harbor a single UHRF family member [91], this gene family was tested at the level of domains. The longest isoforms of the single *D. laeve* UHRF gene (LOC_00011698) and of DNMT1 (LOC_00009210) were scanned with hmmscan (HMMER 3.4, Pfam-A, gathering thresholds) alongside human UHRF1 (Q96T88) and UHRF2 (Q96PU4). The domains scored for conservation of UHRF were SRA (PF02182), RING (PF13445, PF13639, PF00097), tandem Tudor (PF12148), PHD (PF00628), and ubiquitin-like (PF00240). The domains scanned in DNMT1 candidates were RFTS (PF12047), CXXC (PF02008), BAH (PF01426), and the catalytic domain (PF00145). The *D. laeve* UHRF protein returned ubiquitin-like (residues 3 to 75), tandem Tudor (120 to 308), PHD (350 to 395), and SRA (449 to 616) domains; DNMT1 returned RFTS (388 to 528), CXXC (634 to 678), two BAH domains (749 to 874, 973 to 1102), and the MTase domain (1146 to 1594). No RING domain was recovered for any of the three UHRF proteins, human references included, so this is a limit of the gathering threshold scan and no claim about RING dependent H3 ubiquitination is made.

### Genome composition and CpG depletion by region

Genome-wide dinucleotide frequencies were counted over the 31 nuclear chromosomes and the mitochondrial scaffold. The CpG observed-to-expected ratio (CpG O/E) was calculated as the observed count of CG dinucleotides divided by (*C × G*)*/L* over the same interval set, where *C* and *G* are the counts of the two bases and *L* the total length. For the per region panels, the same criteria were used for promoters, exons, introns and intergenic space as in Methylation landscape, genomic compartments and platform agreement, with gene bodies and transposable element copies from the repeat annotation added as additional sets. Every set was made strandless and merged before counting, so bases shared by overlapping features are counted once; region and chromosome combinations shorter than 10 kb were skipped. CpG density, CpG O/E, and GC content were then computed for each region on each chromosome separately, giving one value per chromosome per region. The mitochondrial scaffold is excluded from these values because it lacks introns and TEs and has a low GC content (28.7%, against a chromosomal median of 44.2%).

### Cross species CpG depletion

To ask whether the CpG deamination signature is shared across mollusks, genome-wide dinucleotide frequencies and the CpG O/E were computed for *D. laeve* and four additional mollusk assemblies (*Pomacea canaliculata*, GCF_003073045.1; *Elysia atroviridis*, GCA_059052615.1; *Aplysia californica*, GCF_000002075.1; and *Octopus bimaculoides*, GCF_001194135.2). For each genome the observed dinucleotide frequency was divided by the product of the two constituent mononucleotide frequencies. This is a proxy of the historical, germline deamination signature written into genome composition.

### RNA-seq and tissue expression

RNA-seq reads were aligned with STAR 2.7.11a and gene level counts were obtained with HTSeq 2.0.9 (`htseq-count`, reverse stranded) against the EviAnn annotation for all tissue and condition libraries. For the tail control versus amputated contrast (*n* = 4 control, *n* = 3 amputated), counts were modeled with DESeq2 1.46.0 (design *∼* condition; genes retained if count *≥* 5 in *≥* 2 samples) and log-fold changes shrunk with apeglm 1.28.0. For multitissue analyses, a blind variance stabilizing transform (VST) was applied to genes with count *≥* 10 in *≥* 3 samples. Normalized expression is reported throughout as the DESeq2 baseMean. The differential expression volcano was drawn with EnhancedVolcano 1.24.0.

### Methylation along the annotated gene body, expression deciles and metagenes

Expression deciles were built from the tail RNA-seq count matrix (DESeq2 vst, blind to the design), averaging each gene across libraries and grouping them into ten deciles, so that decile 1 holds the lowest expressed 10% of genes and decile 10 the highest. Methylation along the annotated gene body was computed per gene as the total methylated reads divided by the total read coverage over the CpGs inside the gene, keeping genes with at least five covered CpGs. Three metagene constructions are used. The gene body metagene rescales each gene to 100 bins from TSS to transcription end site (TES, relative position). The TSS metagene uses 100 fixed bins of 100 bp across a window 5 kb either side of the TSS (absolute distance). The discrete region metagene divides the gene neighborhood into nine segments in their genomic order: 5 kb of distal upstream sequence, the 2 kb promoter, first exon, first intron, internal introns, internal exons, last intron, last exon, and 5 kb downstream. For this last construction the longest annotated mRNA of each gene was used, restricted to genes with at least three exons so they contain at least one first, one internal and the last exon. Introns were taken as the gaps between consecutive exons and classified in the same way; each segment was then split into ten equal length bins along the direction of transcription and the mean methylation of each bin computed per expression decile. Segment widths in the figure are drawn proportional to visual weight rather than to genomic length. The body wall version of this panel repeats the identical construction on the PacBio HiFi methylome with expression deciles from body wall RNA-seq.

### Promoter classification

Promoters were classified by CpG O/E and GC content following Weber *et al.* [19] over the region 1300 bp upstream to 200 bp downstream of the TSS, scanned with a sliding 500 bp window at 5 bp offset. Classification used the maximum window O/E: high CpG promoters (HCP) have any window with O/E *>* 0.75 and GC *>* 55%; low CpG promoters (LCP) have no window with O/E *>* 0.48; any remaining promoters are intermediate (ICP). Every promoter level quantity in this section is calculated over that same “Weber region” rather than over the 2 kb upstream window used elsewhere in this work. Every other use of the word promoter in this paper, namely the genomic region compartments of Fig. 2B and the DMP/DMR gene assignment, defines a promoter strand aware as the 2 kb immediately upstream of the TSS and ending at the TSS. A promoter was called methylated at mean *β >* 0.2; the comparison uses protein coding genes with CpG coverage at the promoter and RNA-seq reads in the tail libraries, *n* = 674 HCP, 17,691 ICP, and 599 LCP, with per class and per gene methylation states in table S2 and Data S5. Histograms in figures display the whole promoter CpG O/E and can thus differ from the 0.48/0.75 cutoff thresholds of the sliding window maximum that serves to classify them.

### Transcription factor motif library

The motif enrichment analysis scores one fixed library of position weight matrices (PWMs; pipeline in fig. S14). Matrices are the JASPAR2024 CORE collection queried from the SQLite release (TFBSTools::getMatrixSet, latest version of each identifier). Since mollusks are not included as a JASPAR taxonomic group, vertebrates (879), insects (286), nematodes (103) and urochordates (94), were pooled into 1,362 PWMs. Each matrix was linked to the UniProt accession(s) of its transcription factor through the JASPAR MATRIX_PROTEIN table (one accession per subunit for heterodimers); 32 matrices do not have an accession, 30 of them are *Ciona* profiles, and are listed in Data S4. Canonical sequences for 1,229 accessions were correctly retrieved from UniProtKB 2026_02. Candidate *D. laeve* homologs of each reference TF were found by searching the JASPAR Uniprot reference set against the *D. laeve* EviAnn proteome (85,163 sequences) with DIAMOND v2.1.0 (`blastp –ultra-sensitive`, up to 25 hits per reference protein), collapsing isoforms to locus by maximum bit score. Every candidate locus was retained, because reciprocal best hits are defined for the comparison of two genomes and are conservative for lineage specific expansions, whereas here one proteome is compared with a reference set pooled from several species. Reciprocal best hits and per family gene trees built on the DNA binding domain envelope (MAFFT v7.299, trimAl v1.2 `-automated1`, IQ-TREE 3 with ModelFinder and 1,000 ultrafast bootstraps; the TCR family, with fewer than four sequences, was skipped) were computed as evidence annotations. A locus sister to a clade of vertebrate paralogs was recorded as an ortholog of the clade; reciprocal best hits and these placements are reported per motif in Data S4 and the library does not depend on them.

The expected DNA binding domain of each reference TF was taken from its JASPAR structural class and mapped to the corresponding Pfam-A family (C2H2 to PF00096, Ets to PF00178, homeodomain to PF00046, and so on). Both reference TFs and candidate loci for slugs were scanned with hmmscan (HMMER v3.4, gathering thresholds). A reference/slug TF pair was retained when both proteins contained the expected class domain (9,169 of 9,678 candidate pairs, 617 loci); identity was calculated over the aligned domain (median 56.1%). Ten reference TFs had zero Pfam domains (AT hook factors) and do not pass a domain test. A matrix is retained when its reference TF and a *D. laeve* locus share the expected DNA binding domain and their domain identity clears the per family transfer cutoff of Cis-BP 3.10 [92], scored over the longer domain; no flat identity cutoff was imposed because domain identity is strongly family dependent. Of 1,329 matrices with a Uniprot reference sequence, 1,319 possessed a Pfam domain, 1,203 find a candidate *D. laeve* protein, 1,154 share the expected domain, and 588 clear the Cis-BP identity threshold; these 588 matrices, mapping to 251 loci (median three loci per matrix), form the library, and 166 of them are also reciprocal best hits. The number of matrices remaining after each step is in Data S4.

C2H2 families, whose Pfam model is a single finger, are based on domain identity alone and have a markedly lower confidence. The mapping with evidence type per motif is in Data S4 (sheets jaspar_ortholog_bridge and tf_dlaeve_guide). The DNA binding domain complement of *D. laeve*, 58 of 65 class expected Pfam families across 1,107 candidate TF loci, is shown in fig. S15.

### Promoter motif enrichment by CpG class

The three promoter classes defined by Weber were used as monaLisa bins (calcBinnedMotifEnrR, background = "otherBins"). The 588 PWM library described above was scored with 564 matrices giving at least one hit. Because the Weber criteria define HCP partly by GC content, the classes differ in GC by construction (fig. S16); but monaLisa adjusts for CpG and GC composition when computing enrichment. The library has seven AP-2 matrices (TFAP2A: MA0003.5, MA0810.2, MA0872.1; TFAP2B: MA0811.2, MA0812.2, MA0813.1; TFAP2E: MA1569.2), all mapping to the single *D. laeve* AP-2 gene (fig. S17), so their enrichments are reported as an AP-2 signal. The human comparison repeated the identical classifier and binning on the current human reference assembly (GRCh38, latest RefSeq annotation), restricted to primary chromosomes and to protein coding genes so that the two species’ promoter sets are defined the same way, and scored the JASPAR2024 CORE PWMs annotated to *Homo sapiens* rather than the 588 PWM slug library. The two species’ runs therefore use different motif libraries and different within species backgrounds, and are compared only as a correlation across the motifs scored in both.

### Transposable element methylation

Repeat annotation is reused from [49] (https://doi.org/10.25387/g3.29429681), covering 41.2% of the assembly after merging overlapping copies, with coordinates, family and a Kimura two parameter divergence from the family consensus (the 34 to 38% in Results is the interspersed repeat coverage reported for the assembly by two masking strategies [49]). Copies were assigned to LINE, LTR, DNA, RC and SINE by family prefix; the 16.2% of copies without a resolvable class were dropped. A copy was gene-overlapping if it intersected the merged, strand ignored union of annotated gene bodies, and intergenic otherwise. Per copy methylation on each platform is the number of methylated reads over all CpGs inside the TE copy divided by their total coverage: for WGBS the strand collapsed tail CpG set averaged over the control and amputated pools, for PacBio HiFi the per base calls of the two body wall samples. The platforms quantify 1,511,386 (HiFi) and 1,257,919 (WGBS) copies, and cross platform comparisons use the intersection. Kimura divergence was used as a proxy for copy age, using the adjusted CpG estimate as raw divergence is inflated by CpG to TpG deamination, itself a product of germline methylation (the two agree at *r* = 0.994; the raw value is written as a sensitivity row and reverses the sign of the LTR correlation, +0.008 against *−*0.009). The 0.08% of copies with adjusted divergence greater than 50% (0.24% raw) are saturated, so the age axis is an ordering rather than a calibrated time. TE copies were binned into divergence deciles within each platform. Gene-overlapping and intergenic copies were compared by Mann-Whitney with a rank biserial effect size. The share of copies with *β >* 0.5 was tested by Fisher’s exact test with a 95% confidence interval on the odds ratio. The correlation of TE divergence with methylation was measured by Spearman’s *ρ*. The oldest against the youngest decile were again compared by Mann-Whitney with a rank biserial effect size and a difference in medians. Because 57.0% of HiFi copies (50.8% WGBS) overlap another copy and class sizes reach 10^5^, every *P* value in this section is descriptive and we interpret the effect sizes in the Results. All values are tabulated in `te_statistics_bodywall.tsv` and `te_statistics_wgbs_tail.tsv`.

### Differential methylation

Differentially methylated positions (DMPs) and differentially methylated regions (DMRs) were called with the Bioconductor package DSS (Dispersion Shrinkage for Sequencing data) [93]. DMLtest was run with smoothing on the strand-collapsed data, five read shared CpG universe, comparing control (C1, C2) versus amputated (A1, A2). DMPs were called with callDML (p.threshold = 0.05 on the posterior probability that *|*Δ*β| >* `delta`, with `delta` = 0.10), yielding 17,738 DMPs (9,422 with higher methylation in amputated tissue, “Hyper”; 8,316 “Hypo”). DMRs were called with `callDMR` (`p.threshold` = 0.05, `delta` = 0.10, minimum length 50 bp, minimum 3 CpGs), yielding 1,457 DMRs (767 Hyper, 690 Hypo). As a null, the two label-swapped 2-versus-2 comparisons of the same libraries (C1+A1 versus C2+A2 and C1+A2 versus C2+A1) yield 5,088 and 7,988 DMPs and 306 and 540 DMRs. DMPs and DMRs were assigned to genes overlapping the gene body or the strand aware 2 kb upstream promoter, one rule for both. Before any regional analysis, each DMP and DMR was annotated with its genomic context (Promoter *>* Exon *>* Intron *>* Intergenic, assigning by that priority when a feature overlaps several), which is the classification behind the region distribution and enrichment panels, and with whether it overlaps an annotated TE copy, which feeds the test of whether differential methylation falls on TEs beyond what genomic position alone predicts. Region enrichment was tested by two-sided Fisher’s exact test with Benjamini-Hochberg correction, using a background matched to the geometry of the feature being tested. DMPs, which are single positions, were tested against 200,000 randomly sampled genomic CpGs annotated at their single coordinate. DMRs, which are intervals, were tested against 200,000 random genomic intervals drawn with the same width distribution as the DMRs, each anchored at a randomly chosen tested CpG and annotated over its whole interval. This matters because a wide interval intersects a specific feature far more often than a single background CpG does, so a point background inflates the DMR odds ratios for the more specific categories. Gene symbols were parsed from the GFF `Note=Similar to` field; genes without a symbol are labeled by their `LOC` identifier.

### Gene Ontology and KEGG overrepresentation of differentially methylated genes

The enrichment follows the gene assignment described above: DMPs and DMRs were assigned to genes, and the resulting gene sets were tested for over-representation. No GO annotation database exists for *D. laeve*, so functional annotation was built from STRING v12.0: each *D. laeve* protein was mapped to its STRING ortholog and the per protein GO (biological process, molecular function, cellular component) and KEGG terms of that ortholog were transferred, giving a custom term to gene table. Over-representation was then tested with the enricher function of clusterProfiler 4.14.6 (hypergeometric test, Benjamini-Hochberg adjusted, significance at FDR *<* 0.05 with at least five genes per term), each of the four categories tested separately. The test universe is the annotated genes of the 32 sequences analyzed in this work; genes on unplaced and contaminant scaffolds are excluded, because no analysis here can select them and leaving them in inflates every fold enrichment. The figure shows the DMP-associated set; the DMR-associated set returned no term at FDR *<* 0.05 in any direction. The same STRING based annotation and enricher procedure is used for the promoter class and coexpression module enrichments elsewhere in this work. The human promoter class control, for which an annotation database exists, instead used clusterProfiler::enrichGO on org.Hs.eg.db 3.20.0 (ontologies BP, MF and CC, gene symbols) and, for KEGG, enricher over a locally cached copy of the KEGG human pathway tables with symbols mapped to Entrez identifiers through the same annotation package; the universe is the set of classified human protein coding promoter genes, tested per Weber class with the same Benjamini-Hochberg threshold.

### Relating differential methylation to differential expression

The association between containing at least one DMR and whether a given gene is differentially expressed was tested with Fisher’s exact test. The direction of change was tested separately by correlating each DMR’s methylation difference (amputated minus control) against the log-fold change of its gene with Spearman’s *ρ*, overall and within promoter, gene body, exon, and intron DMRs. Genes exhibiting a DMR, a DMP and a differential expression call were tabulated as a three way intersection, and individual loci from that intersection are shown as genomic tracks.

### WGCNA and DMP enrichment analysis

A signed weighted gene coexpression network was built with WGCNA 1.74 on a blind VST expression matrix. Of 25,413 chr1-31 genes, 21,726 passed a low count filter (*≥*10 reads in *≥*3 libraries); four outlier libraries (T1S5, dcrep4, R6, irrep7) were removed by Euclidean clustering, leaving 40 of 44. The variance quantile filter was swept from 0.20 to 0.60 and the most aggressive cutoff still satisfying the scale free criterion (*R*^2^ *≥* 0.85 at some power *≤* 20) was kept: quantile 0.45, retaining 11,949 genes, at soft thresholding power 20 (*R*^2^ = 0.858; sweep in Data S2). Modules were detected with `blockwiseModules` (signed network and TOM, single block, `minModuleSize` = 20, `mergeCutHeight` = 0.25), and module eigengenes were correlated (Pearson, Benjamini-Hochberg) to binary tissue and condition traits. Enrichment of DMP-associated genes per module was tested on the 2,832 genes to which a DMP was assigned one-to-one (gene body or 2 kb upstream promoter, one gene per DMP; smaller than the 3,055 genes with a DMP because that count allows two genes per DMP) by a two-sided Fisher’s exact test against the rest of the network, Benjamini-Hochberg adjusted across modules; modules with FDR *<* 0.05 and odds ratio *>* 1 were passed on to the ontology analysis. A Cochran-Mantel-Haenszel version stratified by gene length quintile is provided as a sensitivity analysis (Data S2). Hub genes were the top decile of intramodular connectivity within each module with *|*kME*| ≥* 0.80 (1,202 genes). GO and KEGG overrepresentation used a STRING v12 ortholog mapping with clusterProfiler::enricher (hypergeometric, BH), with the universe restricted to network genes annotated in the tested category.

### Low methylated regions and TF motif enrichment

Low methylated regions were identified with MethylSeekR 1.46.0 [63] on the pooled tail methylome (four samples summed), restricted to CpGs covered *≥*10*×* in each sample (15,108,034 of 25,439,112, 59.4%) and excluding the mitochondrial scaffold. No partially-methylated domains were present (*α* unimodal distribution), so `segmentUMRsLMRs` was run without `PMDs`, with `meth.cutoff` = 0.5 and `nCpG.cutoff` = 3; UMRs and LMRs are separated by the package’s 30 CpG rule. To test `nCpG.cutoff`, a CpG island annotation was built with the Takai and Jones criteria [94] (GC *≥*55%, ObsCpG/ExpCpG *≥*0.65, *≥*500 bp): 44,060 islands, 64.0 Mb (3.6% of the genome, median 709 bp, 38.8% of island bp inside annotated TEs). `calculateFDRs` against this annotation returned estimates above 100% at every cutoff (minimum 194%), so the calibration, developed for CpG island-rich vertebrate methylomes, is uninformative here and `nCpG.cutoff` = 3 was kept (13,540 UMRs, 4,284 LMRs). As a cross-check with a different statistic and background, UMR promoters, LMRs and DMRs were also tested with HOMER `findMotifsGenome.pl` v5.1 (`-size given`, `-len 6,8,10,12`, `-nomotif`), a binomial test against a matched random genomic background. JASPAR PWMs were converted with universalmotif 1.24.2; because `write_homer` emits log_2_ thresholds while HOMER scores in natural log, per motif thresholds were set to 80% of each matrix’s maximum log-odds (`threshold.type` set to `logodds.abs`), without which HOMER returns zero hits for every motif. UMR promoters were UMRs shorter than 5 kb overlapping a promoter (2 kb upstream to 200 bp downstream of the TSS) as in the annelid study [21], with the additional requirement that at least 80% of the UMR width lie in the promoter, giving 515 regions; LMRs (*n* = 4,284) and DMRs (*n* = 1,457) were tested as called. The UMR promoter run used a CpG matched background (`-cpg`), more conservative than the GC-matched default of the annelid and sponge studies [21, 22]; LMRs and DMRs used the GC matched default, so the two are not directly comparable. The same 588 JASPAR2024 PWMs were supplied as the known library (`-mknown`) rather than HOMER’s vertebrate set. Motifs are reported by fold-enrichment (percentage of targets over percentage of background), because short AT rich motifs present in more than 95% of both reach significance at fold changes near unity; panels show up to the ten highest fold motifs at FDR *<* 0.05, fold *≥* 1.5 and at most 95% target occurrence, after collapsing families sharing a 6 bp consensus substring, with HOMER’s own logos; for the UMR promoters this discarded, of the 307 motifs at FDR *<* 0.05, 94 present in more than 95% of the target regions and 169 with fold enrichment below 1.5; the remaining 44 collapse into 13 families, of which the eight with a HOMER logo are shown in Fig. 10A.

### Statistical analysis

All tests are two sided and were run in R 4.4.1 (Bioconductor 3.20) (software and database versions in table S4) with a fixed random seed (20260426). Unless stated otherwise, multiple testing within a family of tests was controlled with the Benjamini-Hochberg false discovery rate, and significance was taken at FDR *<* 0.05. Enrichment in 2 *×* 2 contingency tables (genomic region, module membership) was tested by Fisher’s exact test against a background matched to the geometry of the feature being tested: single CpGs for DMPs, width matched random genomic intervals for DMRs. Differentially methylated genes are longer than the genome median (DMR genes 3.1 times longer), and gene set enrichments are reported as describing which genes are differentially methylated. Associations between methylation and expression were tested by Spearman rank correlation and are reported with the number of genes contributing to each estimate; whether DMR-associated genes are more often differentially expressed was tested by Fisher’s exact test on the 19,372 genes with both methylation and expression data, 862 of them DMR-associated. Two group comparisons of continuous quantities were tested by the Mann-Whitney rank sum test and reported with the rank biserial correlation as an effect size. Differential methylation was called by the Bayesian procedure in DSS, in which `callDML` and `callDMR` select on the posterior probability that the methylation difference exceeds `delta` = 0.10. Differential expression is reported throughout under one definition, DESeq2 adjusted *P <* 0.05 together with *|* log_2_ fold change*| ≥* 1, giving the 143 gene set used in every comparison here; a threshold on adjusted *P* alone would give 1,776 genes and is not used anywhere in this article. Motif enrichment was assessed at FDR *<* 0.05, in at least one bin for the binned monaLisa tests and against a matched genomic background for the HOMER tests, and motifs are ranked by fold enrichment rather than by *P* value, because short, near ubiquitous motifs reach significance on sample size alone. Sample sizes are given with each result in the text and in the figure legends.

## Acknowledgments

We thank Petr Svoboda and Gerardo del Toro for insightful comments and discussion of the results of this work. We thank the support of the supercomputing cluster at the National Laboratory for Advanced Scientific Visualization (Laboratorio Nacional de Visualización Científica Avanzada, LAVIS-SECIHTI: Luis A. Aguilar Bautista, Alejandro Ávalos Fernández, and Alejandro de León Cuevas). We also thank Carlos Lozano Flores and Ma. Laura González Dávalos for technical support. Some of the analysis were performed on computational resources provided by the National Academic Infrastructure for Supercomputing in Sweden (NAISS), funded by the Swedish Research Council under Projects NAISS 2025/22-778 and NAISS 2025/23-251. Wilbert Gutiérrez was supported by post-doc fellowships DGAPA-UNAM and SECIHTI (CVU:636047).

## Author contributions

**Conceptualization:** Jerónimo R. Miranda Rodríguez, Minerva S. Trejo Arellano. **Formal Analysis:** Rafael Lopez Tellez. **Investigation:** Rafael Lopez Tellez, Jerónimo R. Miranda Rodríguez. **DNA Extraction:** Wilbert Gutiérrez-Sarmiento, Jerónimo R. Miranda Rodríguez. **Sequencing:** Javan Okendo, Shawn M. Burgess. **Software:** Rafael Lopez Tellez, Wilbert Gutiérrez-Sarmiento, Jerónimo R. Miranda Rodríguez. **Supervision:** Jerónimo R. Miranda Rodríguez, Alfredo Varela Echavarría. **Writing - Original Draft:** Rafael Lopez Tellez, Jerónimo R. Miranda Rodríguez. **Writing - Review & Editing:** Wilbert Gutiérrez-Sarmiento, Diego Alfredo Brito Domínguez, Minerva S. Trejo Arellano, Javan Okendo, Shawn M. Burgess, Alfredo Varela Echavarría, Jerónimo R. Miranda Rodríguez. **Funding Acquisition:** Alfredo Varela Echavarría, Jerónimo R. Miranda Rodríguez, Shawn M. Burgess.

## Use of AI tools

We used AI assistants from Anthropic: Claude Science (model Claude Fable 5.2) to help write and debug analysis code, and Claude Code (model Claude Fable 5.2) to help draft portions of the text. All code, outputs and text were reviewed, re-run and verified by the authors, who take full responsibility for the content.

## Data, code, and materials availability

All data needed to evaluate the conclusions of the paper are present in the paper and/or the Supplementary Materials. Raw whole genome bisulfite sequencing reads have been deposited in the NCBI Sequence Read Archive under BioProject PRJNA1035784 (SRR41171582 to SRR41171585, to be released on publication). The tail RNA-seq libraries (SRR26669388 to SRR26669394) and the body wall libraries (SRR26944018 to SRR26944027) are available under the same BioProject, and the head, juvenile and ovotestis libraries under BioProject PRJNA1213857. Processed per-CpG methylation calls have been deposited in the NCBI Gene Expression Omnibus under accessions GSE356572 and GSE356574 (whole genome bisulfite sequencing of control and amputated tails, and PacBio HiFi body wall methylomes; to be released on publication).

All analysis code is archived in a permanent public repository: https://github.com/RafaLopezTz551/dleave_methylation and in https://zenodo.org/records/24805295?preview=1&token=eyJhbGciOiJIUzUxMiJ9.eyJpZCI6Ijc4OTFhZTMzLTAwZWMtNGQ4My1hZjBhLWE3Y2Y5NjUxNzAyYSIsImRhdGEiOnt9LCJyYW5kb20iOiI4NzI4MDYzZTE2ZDlkMjNjMGJmNjBiNjUzNjllMTdmMiJ9.-9ySh_fLofe6-53zj7EL-iDx8BtLwbVhpVgL9d7iTTAeVpC6H_uxARDyYiGZE3ai11ZNgoVxbA4FznX5Mo1LSA

## Supplementary Materials

Figs. S1 to S17

Tables S1 to S4

Data S1. GO and KEGG overrepresentation for human promoter CpG classes (file).

Data S2. WGCNA parameter sweep and length adjusted module enrichment (file).

Data S3. GO and KEGG overrepresentation for DMP and DMR associated genes, by direction of change (file).

Data S4. JASPAR motif to *D. laeve* gene assignment (file).

Data S5. Promoter CpG class, methylation state and expression per gene (file).

**Figure S1.**
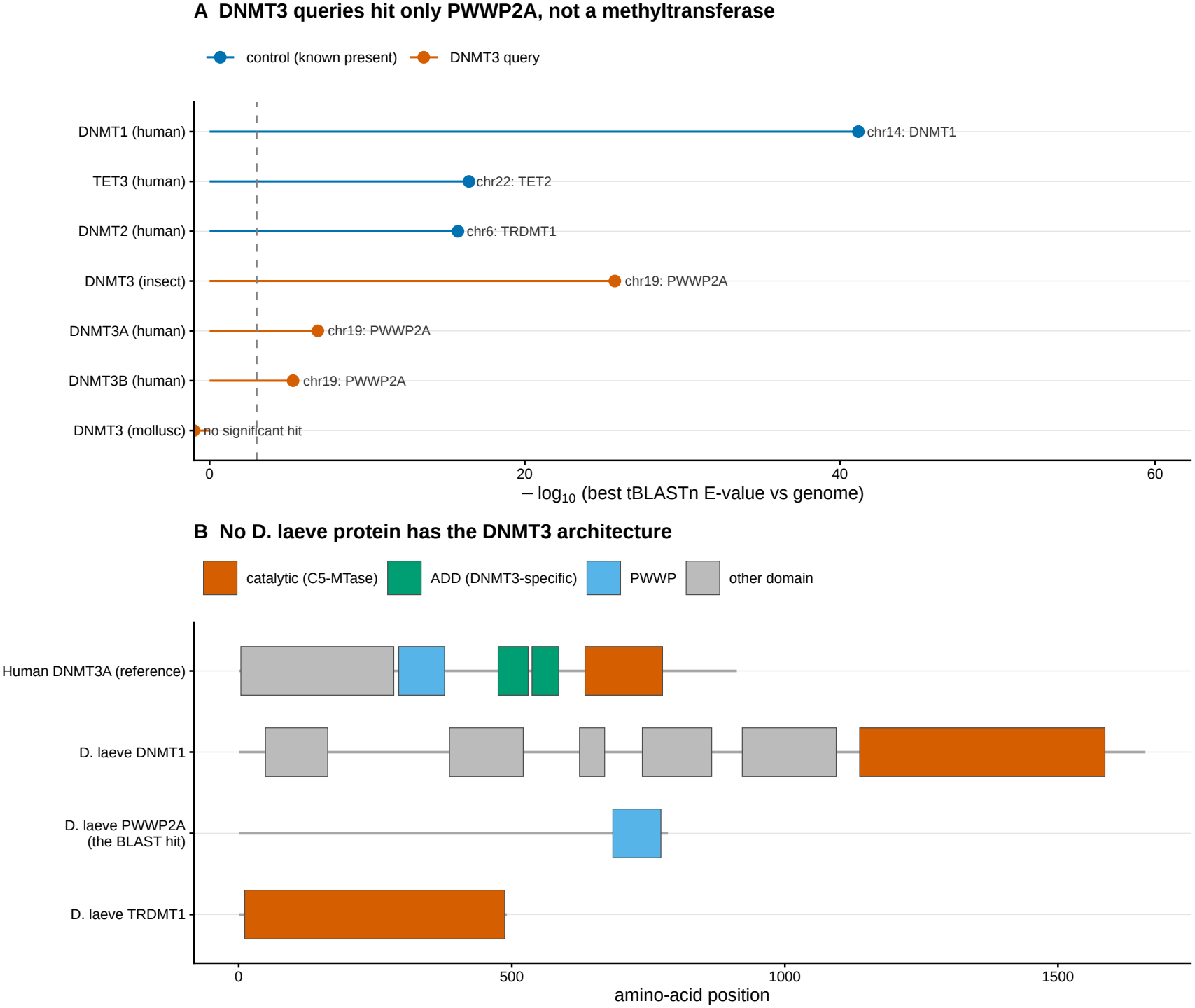
DNMT3 is absent from the *D. laeve* genome. (**A**) Annotation free tBLASTn of DNMT3A/3B (human) and DNMT3 (oyster, insect) against the chr1-chr31 assembly translated in all six reading frames, with DNMT1, DNMT2 and TET3 as positive control. DNMT3 queries hit only PWWP2A, not a methyltransferase (*−* log_10_ of the best tBLASTn E-value against the genome). (**B**) No *D. laeve* protein found by the survey above has the characteristic DNMT3 domain architecture.

**Figure S2.**
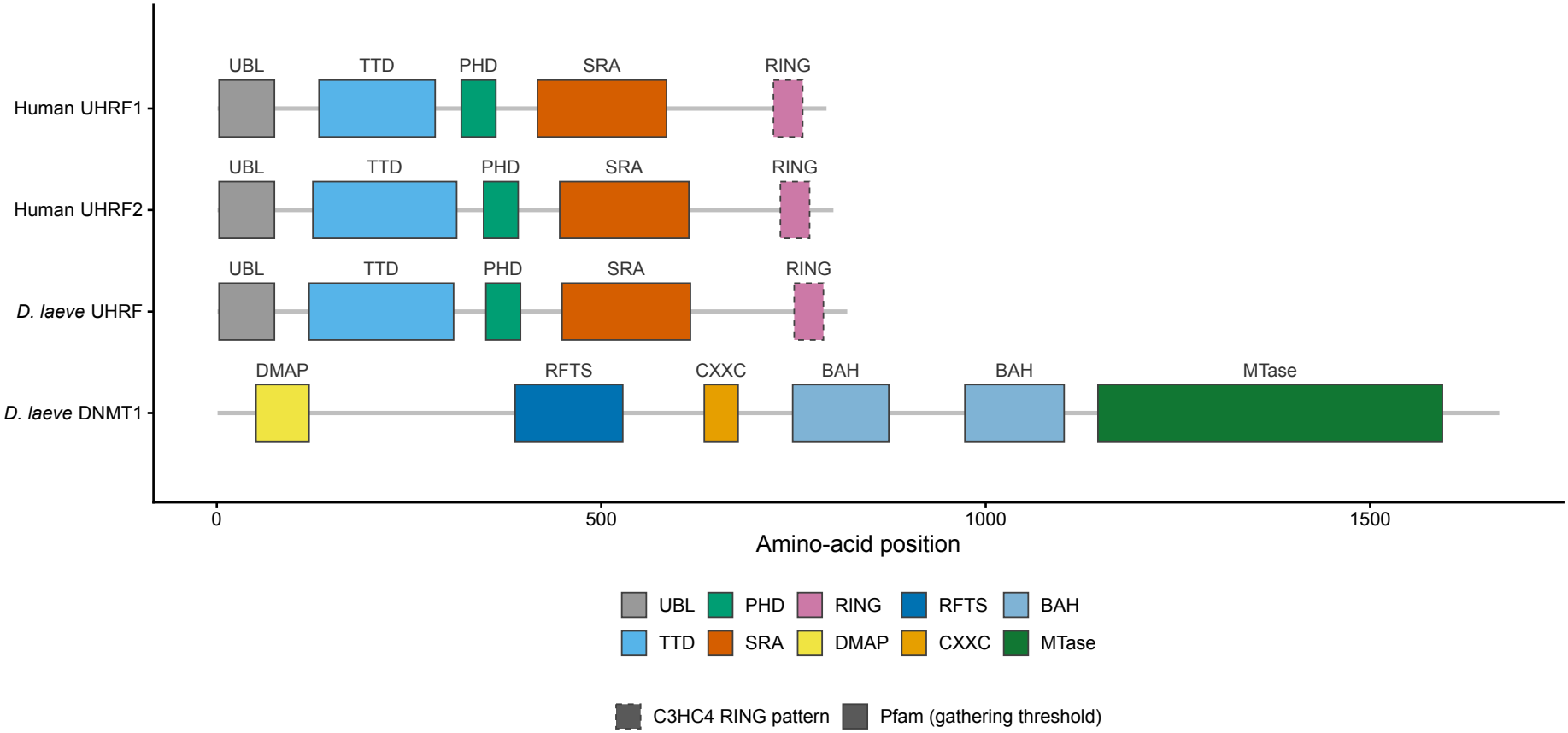
Domain architecture of the maintenance methylation module. Pfam domains (`hmmscan`, gathering threshold cutoffs) of the single *D. laeve* UHRF family protein and DNMT1, compared with human UHRF1 and UHRF2 references. The *D. laeve* UHRF protein retains the SRA domain that binds hemimethylated CpG, together with the tandem Tudor, PHD and UBL domains, and DNMT1 retains the RFTS domain through which it is recruited. No RING domain was recovered under these cutoffs for any protein in the comparison, including human UHRF1, so this scan is not informative about the ubiquitination step. The comparison shows that the maintenance module is intact at the level of domains in the single UHRF gene of this genome.

**Figure S3.**
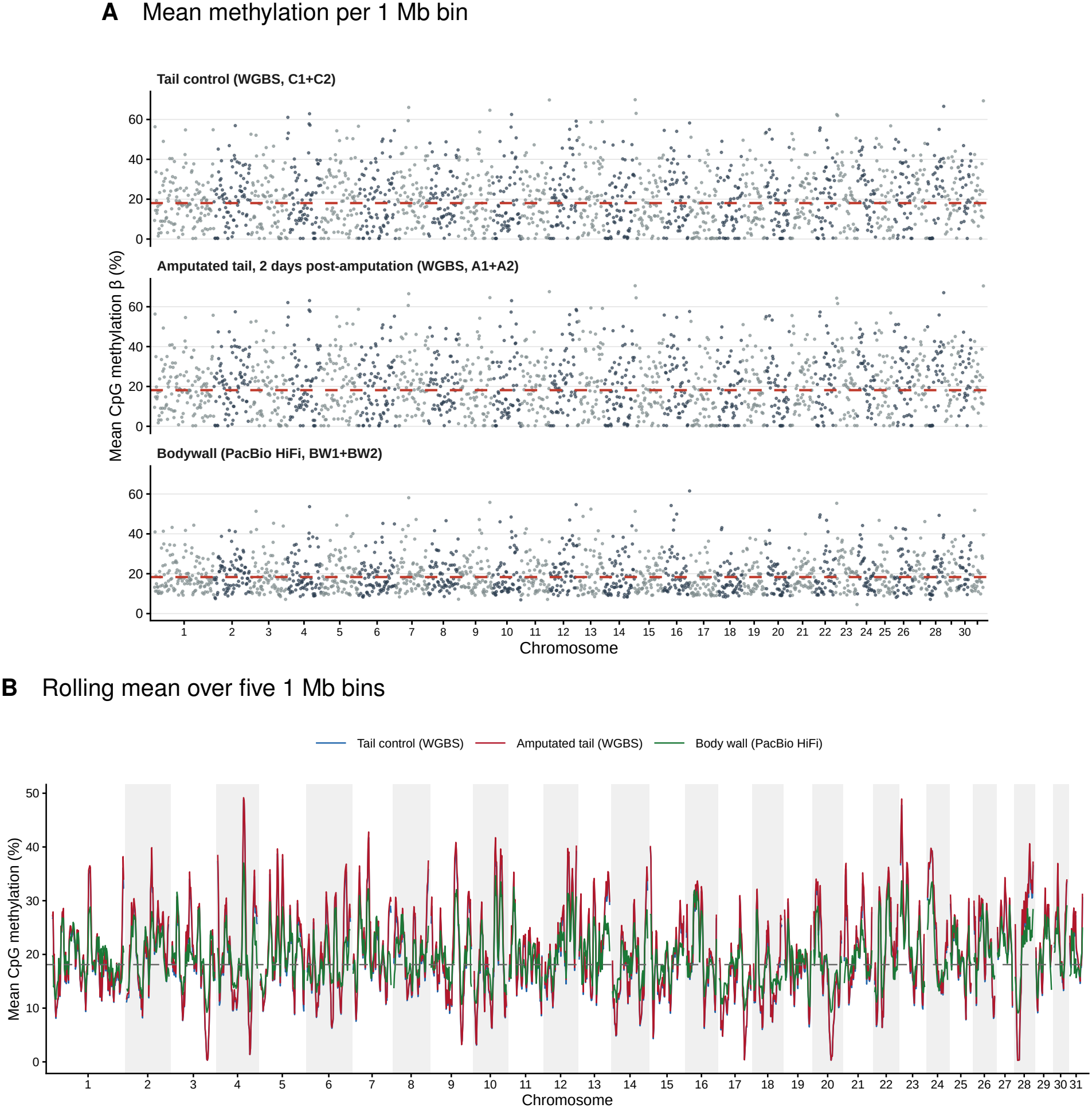
Genome-wide methylation profile in 1 Mb bins. (**A**) Mean methylation in 1 Mb bins along the 31 chromosomes in the amputated tail, tail control and body wall methylomes (the mitochondrial scaffold is shown in fig. S4). Red line, genome-wide mean (18.1%). (**B**) The same bins as a centered rolling mean over five bins per chromosome; dashed line, genome-wide mean. The two tail methylomes overlap (Pearson *r* = 0.999 across 1 Mb bins), while the body wall profile follows the same peaks and troughs with a smaller amplitude (each methylome is averaged over its own CpGs here; for CpGs shared by both platforms see Results).

**Figure S4.**
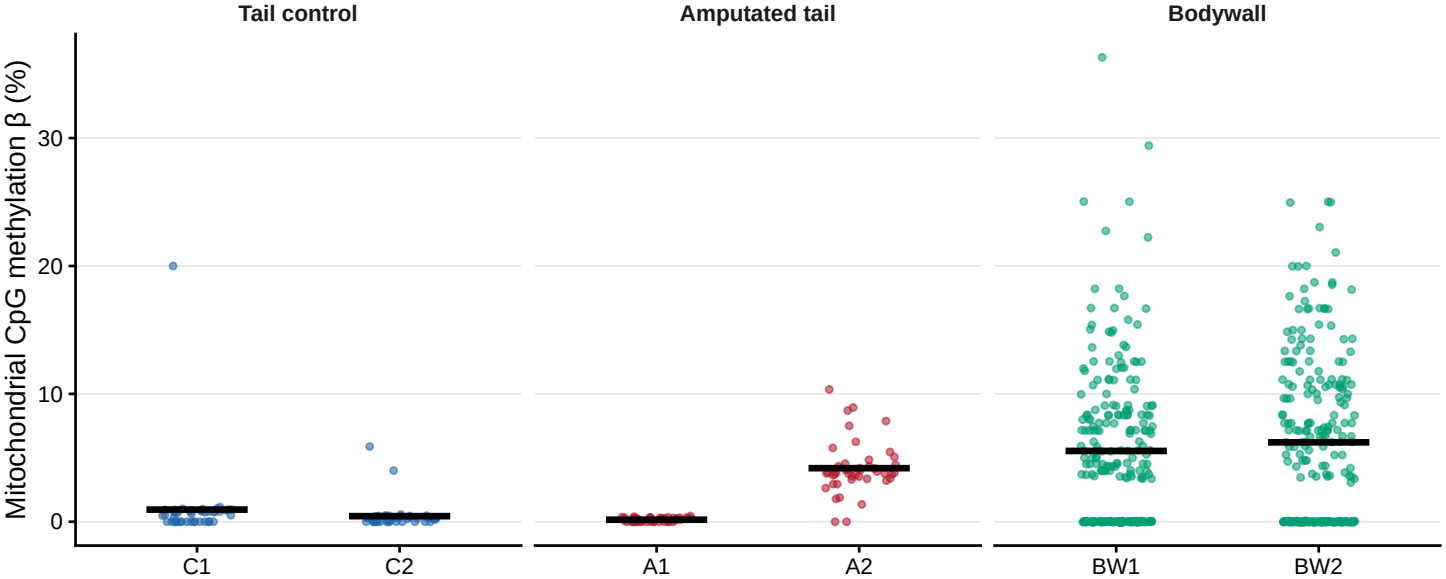
Mitochondrial methylation across the three sample groups. Per site CpG methylation on the mitochondrial scaffold (HiC scaffold 1563, 47 kb). WGBS retains 44 of its CpGs at *≥* 5 reads in all four samples; HiFi sites are those covered at *≥* 5 reads in both samples. Points are individual sites; black bars are per sample means across these sites. The scaffold is essentially unmethylated in all samples on both platforms: values sit near the 0.28% bisulfite conversion error floor for three of four WGBS samples, and the HiFi values, at *∼*17.5*×* coverage on this scaffold, lie within the kinetics calling noise floor.

**Figure S5.**
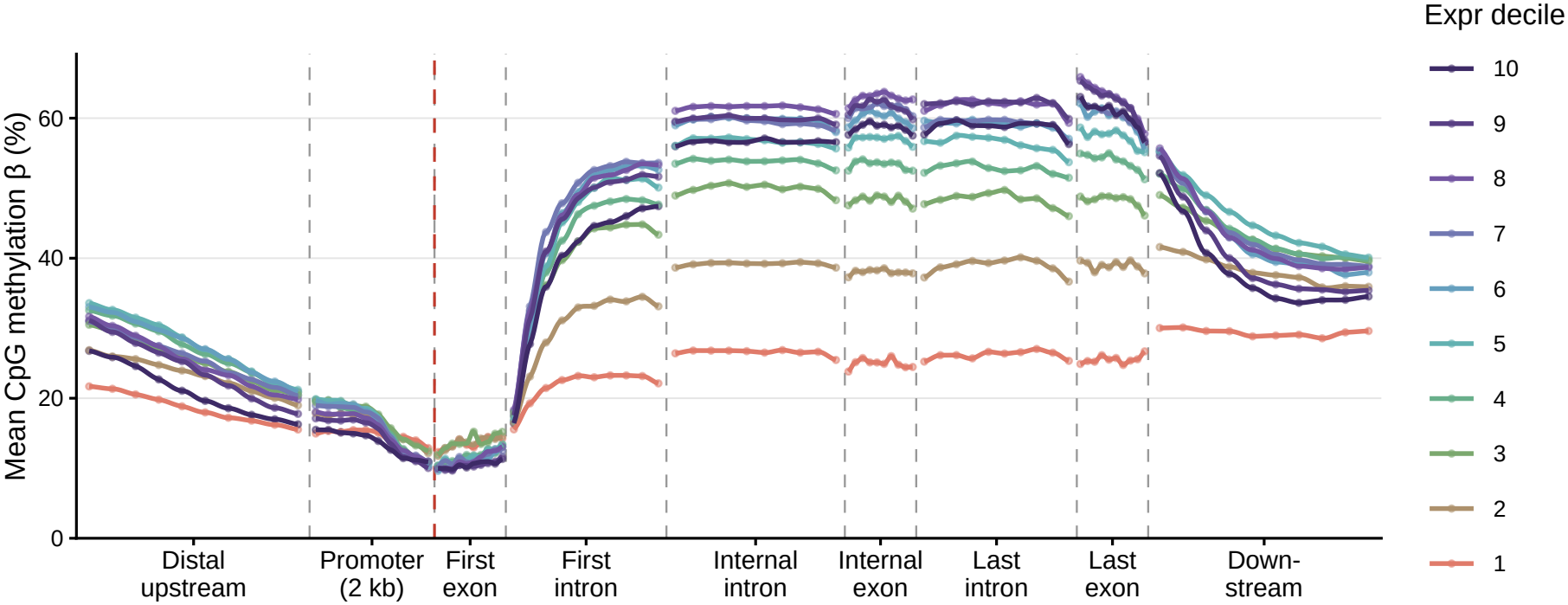
Discrete region metagene of the PacBio HiFi body wall methylome. The nine segments of Fig. 3B computed on the two PacBio HiFi body wall libraries (14,932 protein-coding genes with *≥* 3 exons; expression deciles from body wall RNA-seq). The gene body architecture matches the amputated tail, however methylation scales less steeply with expression in body wall.

**Figure S6.**
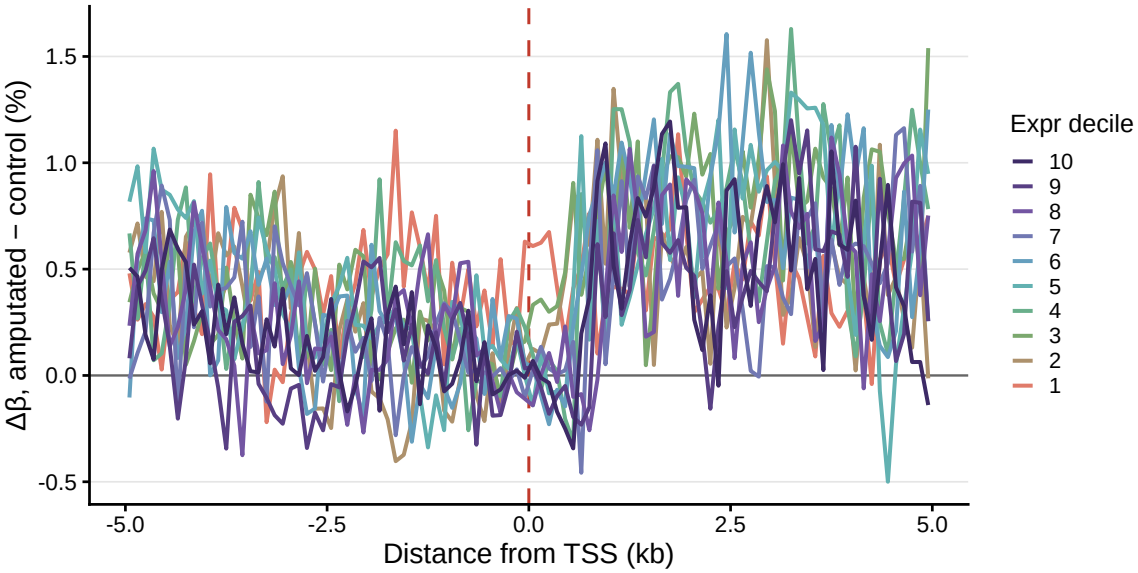
Methylation change around the TSS by expression decile. The difference between the two tail conditions (Δ*β*, amputated *−* control) on the same TSS *±*5 kb grid as Fig. 3C. No expression decile shifts by more than 1.6 percentage points anywhere in the window, showing directly that the methylation architecture around the TSS is unchanged at this stage of regeneration.

**Figure S7.**
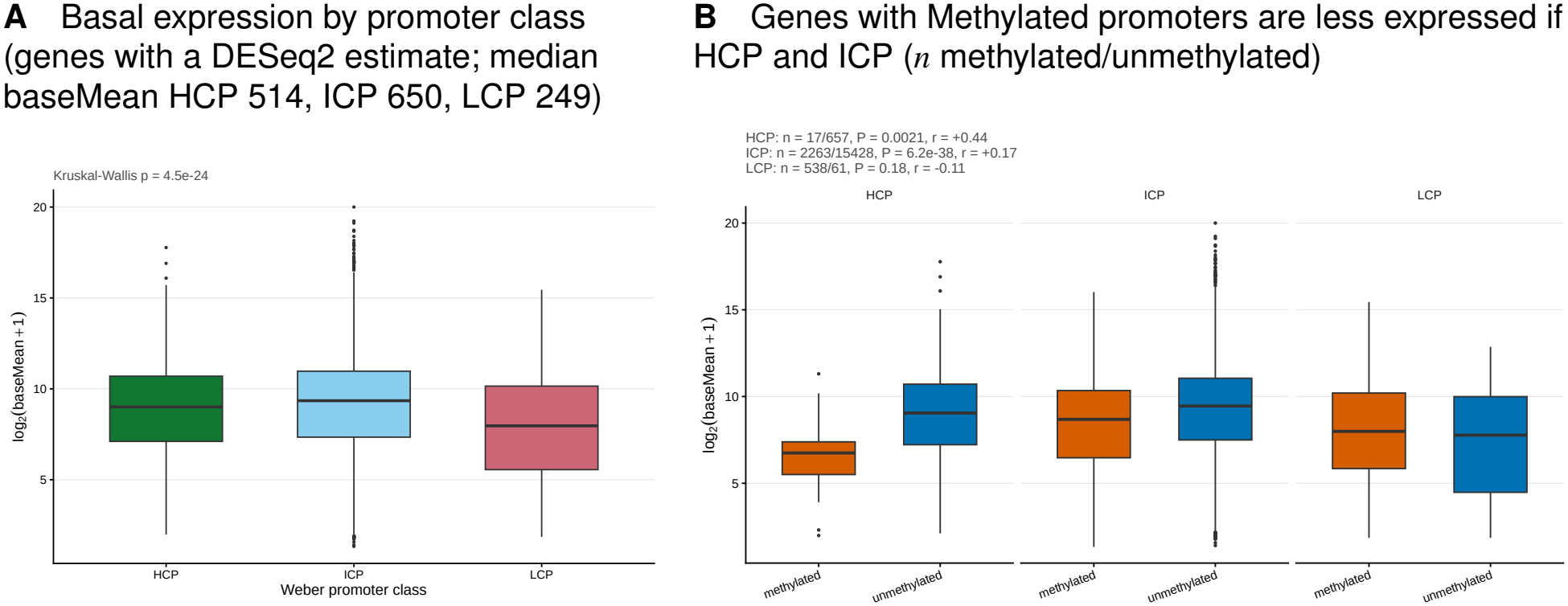
Promoter class, promoter methylation and expression. (**A**) Baseline expression (log_2_ DESeq2 baseMean +1, tail libraries) of protein coding genes by Weber promoter class; median baseMean 514 (HCP, *n* = 732), 650 (ICP, *n* = 17,822) and 249 (LCP, *n* = 624). (**B**) The genes with promoter CpG coverage (*n* = 674 HCP, 17,691 ICP and 599 LCP) split by promoter methylation state (mean methylation level *β >* 0.2 are classified as methylated). Methylated promoters are expressed below unmethylated ones at HCP (17 versus 657 genes; Mann-Whitney *P* = 0.002, rank biserial 0.44) and ICP (2,263 versus 15,428; *P* = 6 *×* 10*^−^*^38^, rank biserial 0.17) but not at LCP (538 versus 61; *P* = 0.18). Boxes span the interquartile range, whiskers 1.5 times it.

**Figure S8.**
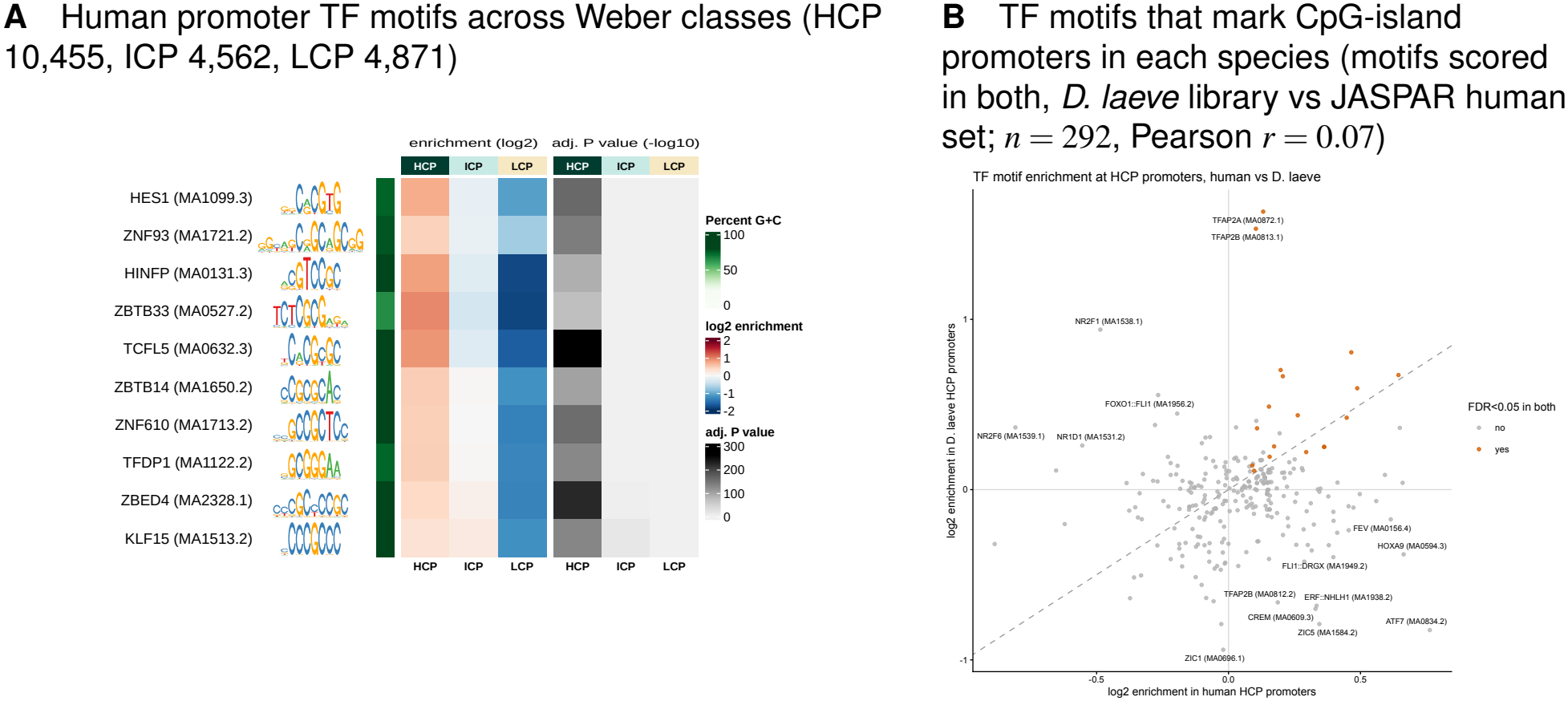
Promoter motif enrichment by Weber class in human, and its correspondence with *D. laeve*. (**A**) The classifier and binned enrichment of Fig. 5A applied to human GRCh38 protein coding promoters (HCP 10,455, ICP 4,562, LCP 4,871) with the JASPAR2024 human motif set; the ten motifs with the largest HCP enrichment are shown (color red-blue: log_2_ enrichment; grey scale: BH adjusted *P*; green strip: G+C content of each motif). (**B**) HCP enrichment in human against *D. laeve* for the 292 motifs scored in both species (Pearson *r* = 0.07, 95% CI *−*0.05 to 0.18, *P* = 0.25); orange, motifs at FDR *<* 0.05 in both (18). TFAP2A (MA0872.1) and TFAP2B (MA0813.1) are the outliers: strongly HCP enriched in the slug, near zero in human.

**Figure S9.**
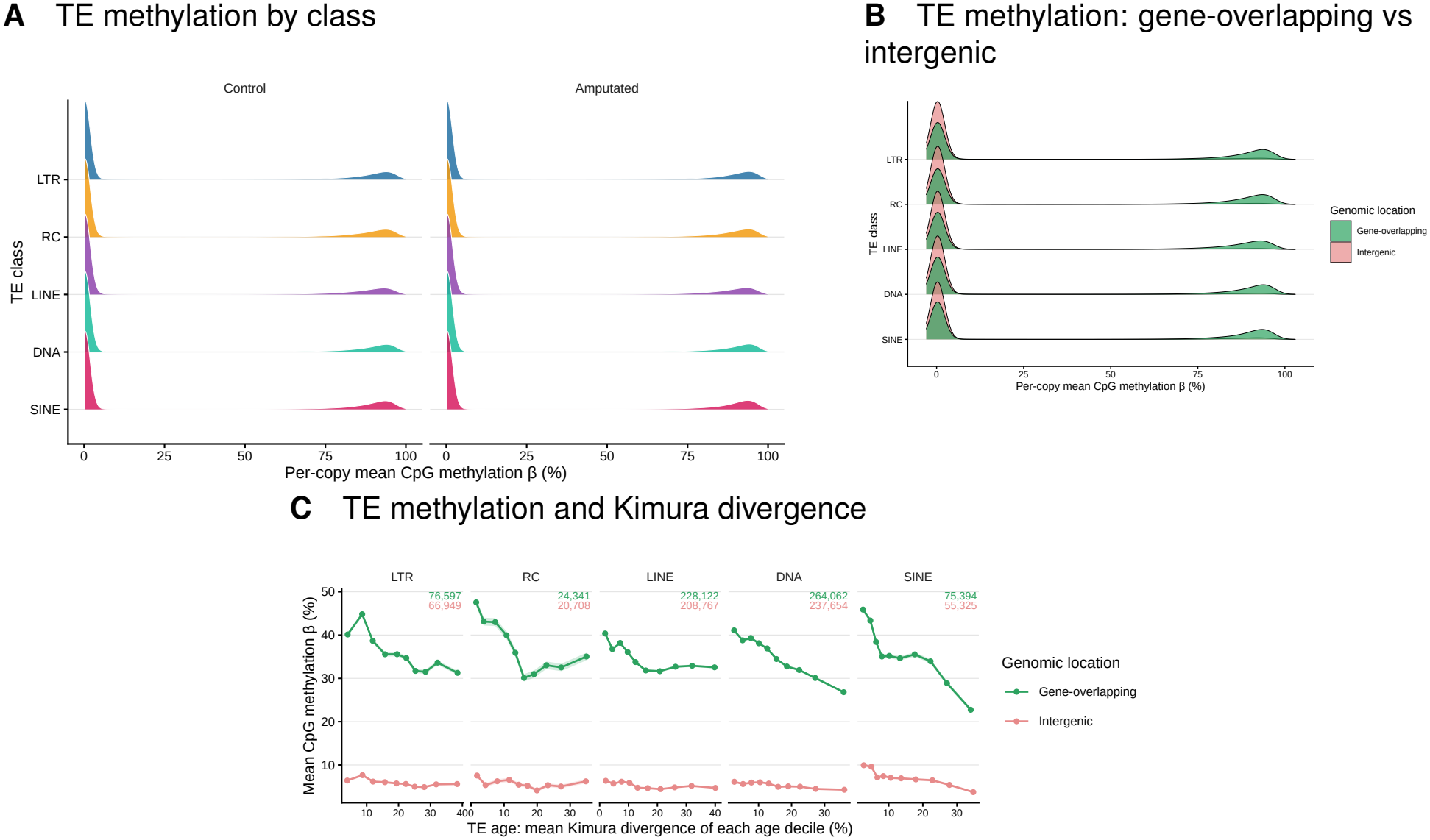
Transposable element methylation measured by bisulfite sequencing in tail, control against amputated tail. The bisulfite counterpart of Fig. 6, on the four tail libraries (1,257,919 repeat copies with data, against 1,511,386 on the PacBio HiFi body wall methylome). Panels as in Fig. 6: (**A**) methylation by TE class, (**B**) intergenic against gene body copies, (**C**) methylation by Kimura divergence decile. Methylation does not change between control and amputated tail (mean per copy change 0.1 percentage points of *β*; 0.9% of copies change by more than ten percentage points in either direction).

**Figure S10.**
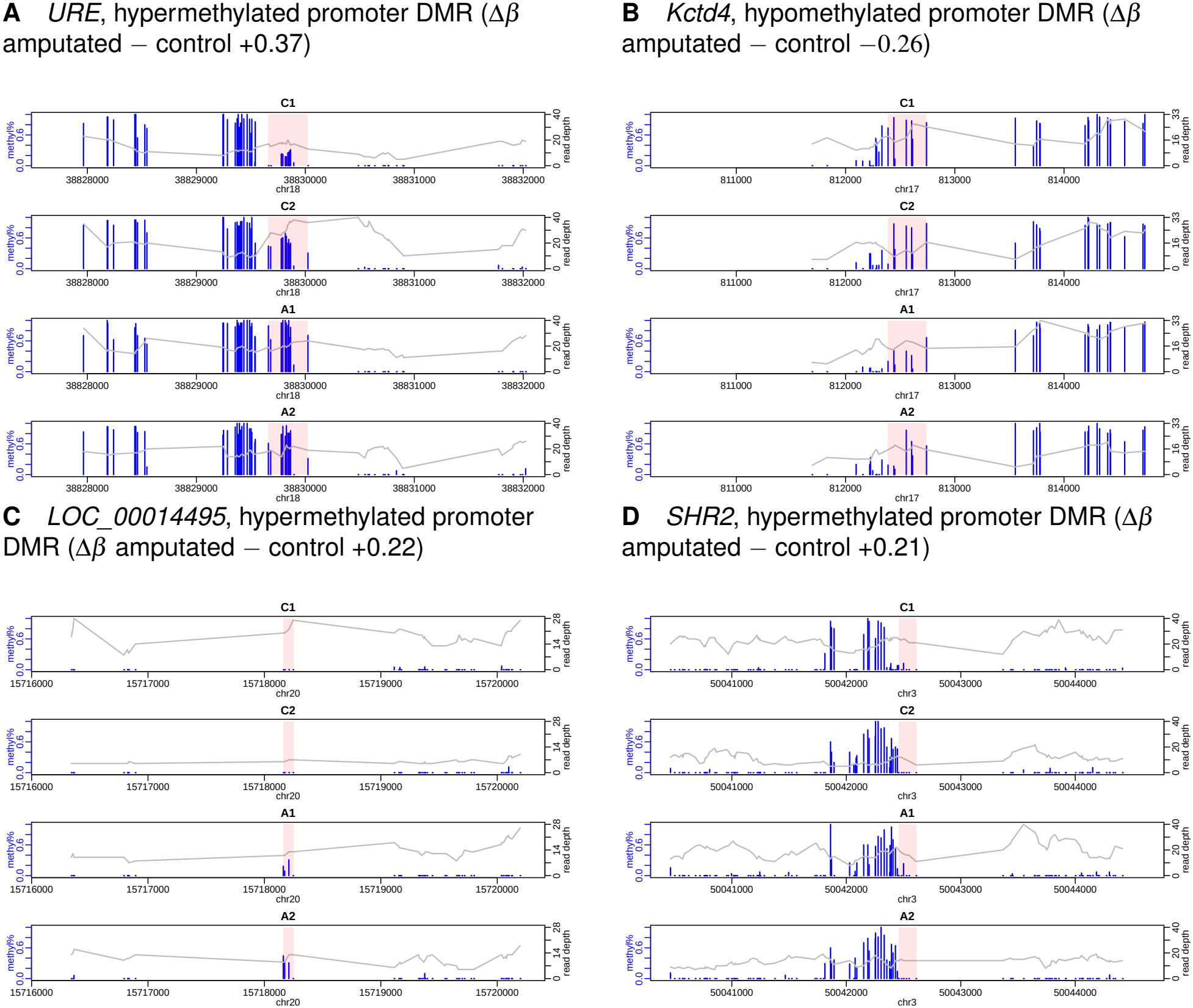
Methylation tracks at the four HCP promoters that overlap a DMR. Smoothed DSS methylation profiles (control versus amputated) at the promoter DMRs of (**A**) *URE* (hypermethylated, Δ*β* +37 pp), (**B**) *Kctd4* (hypomethylated, *−*26 pp), (**C**) LOC_00014495 (hypermethylated, +22 pp) and (**D**) *SHR2* (hypermethylated, +21 pp); coordinates and expression statistics in table S3. None of the four genes is differentially expressed, and the direction of the methylation change does not predict the sign of the (non significant) expression change.

**Figure S11.**
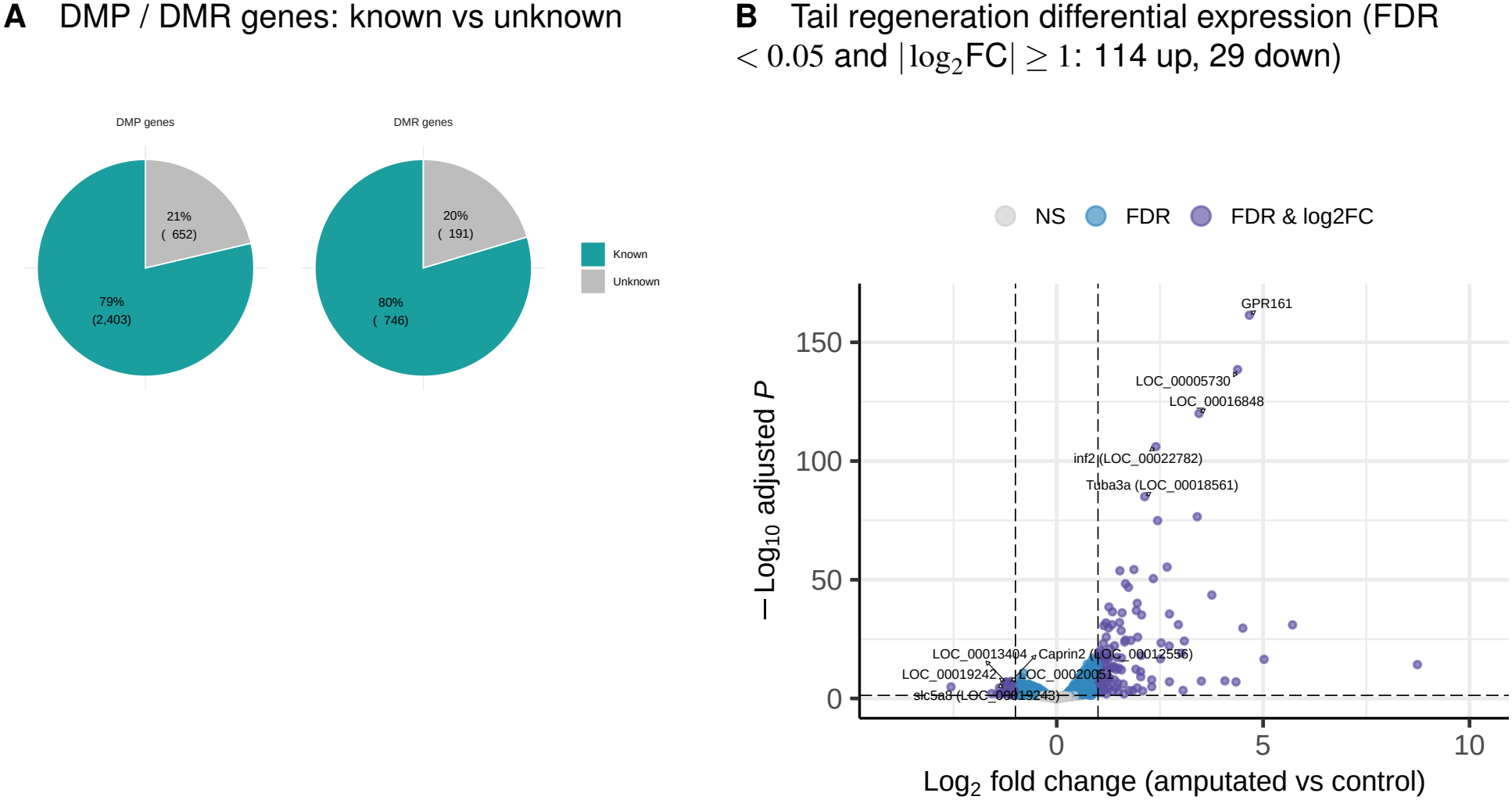
Annotation of DMP and DMR genes and differential expression in the regenerating tail. **(A)** Annotated versus unannotated DMP/DMR genes. (B) Differential expression (DESeq2, *n* = 4 control versus *n* = 3 amputated libraries): 114 genes upregulated and 29 downregulated at *P*_adj_ *<* 0.05 and *|* log_2_ FC*| ≥* 1, the 143 gene set used throughout.

**Figure S12.**
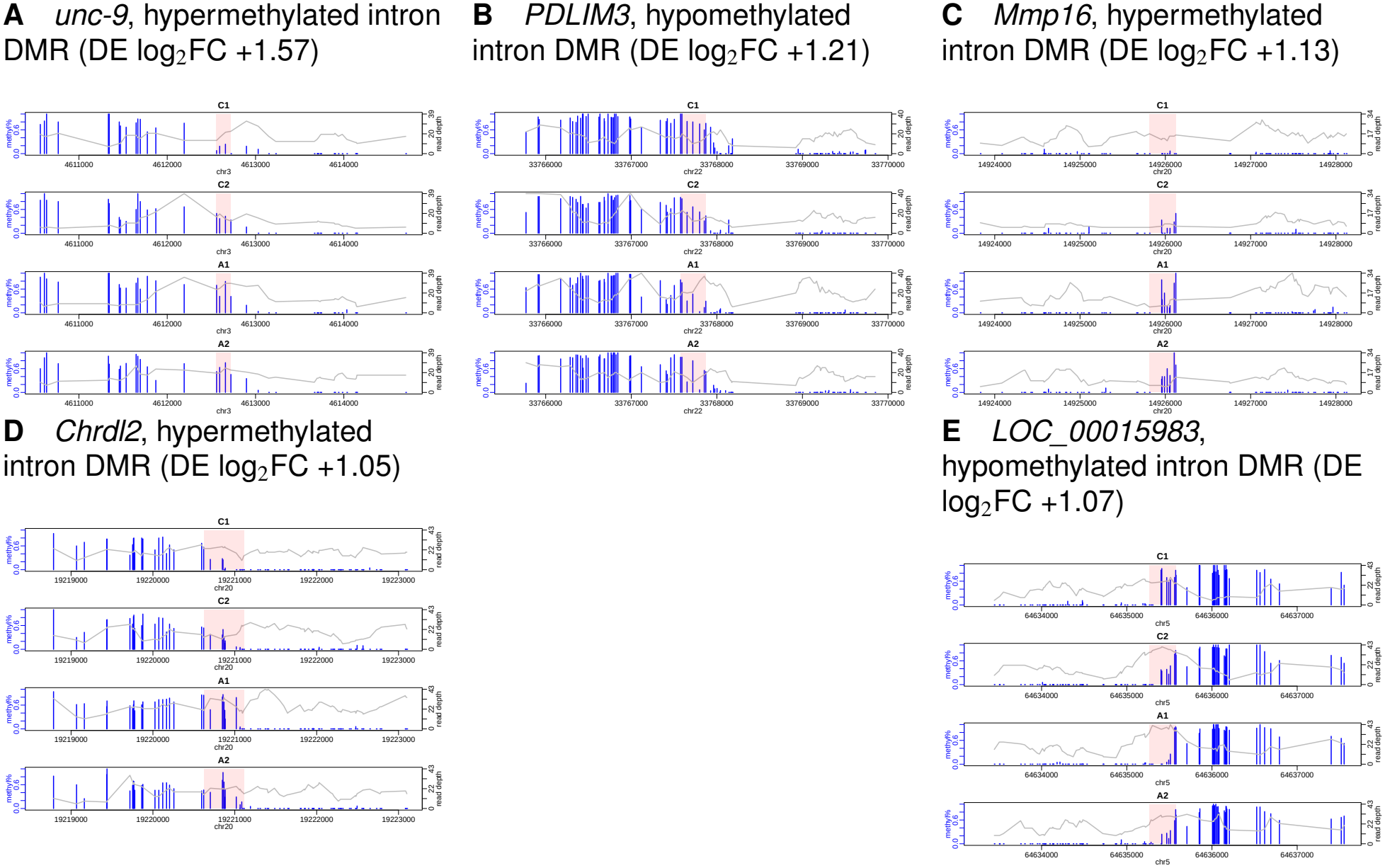
Methylation tracks at the five genes that are both differentially methylated and differentially expressed. Smoothed DSS methylation profiles (control versus amputated) at the DMRs of (**A**) *unc-9*, (**B**) *PDLIM3*, (**C**) *Mmp16*, (**D**) *Chrdl2* and (**E**) LOC_00015983, the only genes in the strict 143 gene differential expression set that also contain a DMR. In every case the DMR falls in an intron and the gene is upregulated (log_2_FC 1.05 to 1.57), so the methylation change does not sit at the promoter of the responding gene.

**Figure S13.**
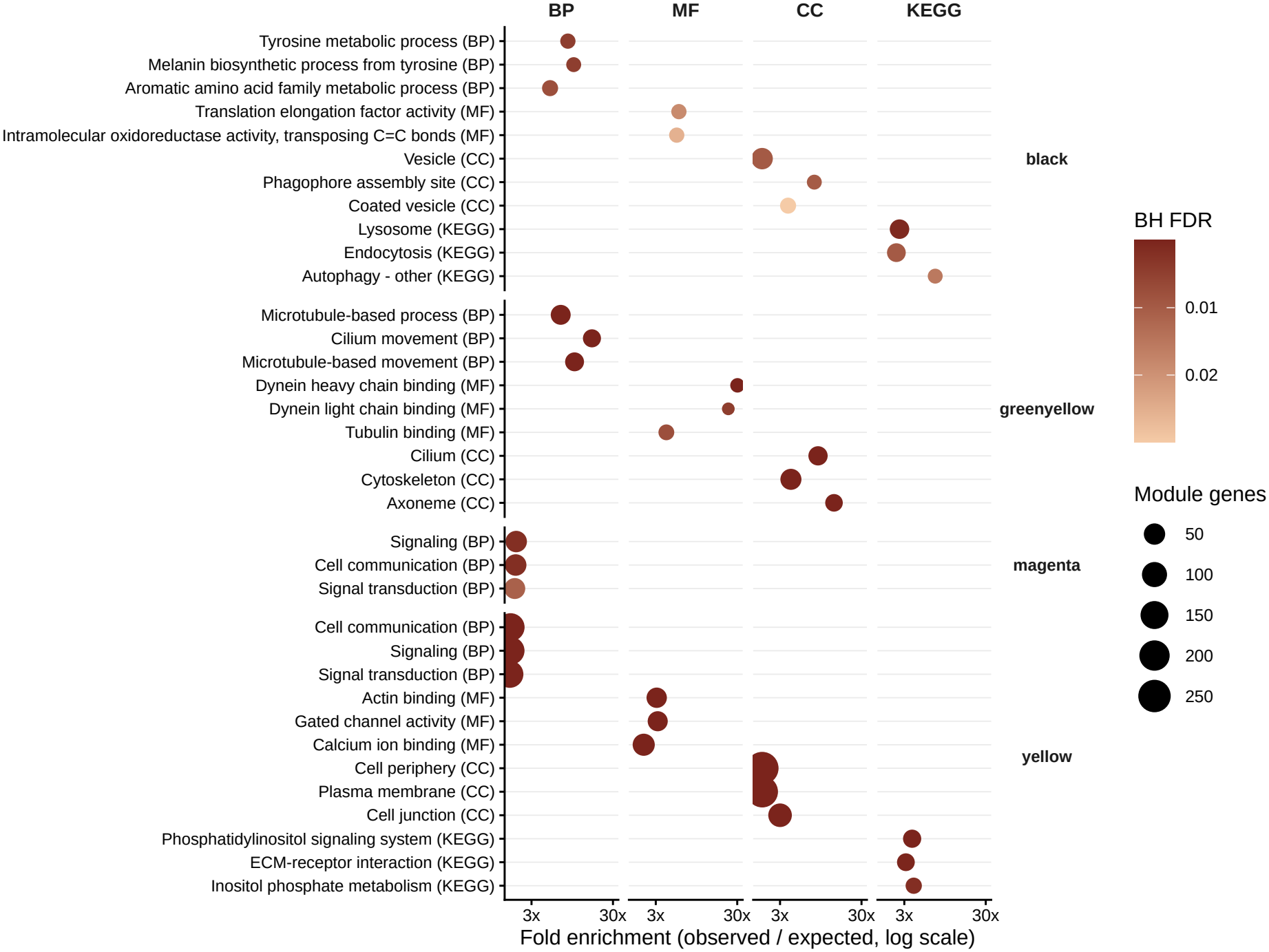
Gene Ontology and KEGG enrichment of the methylation enriched coexpression modules. The three terms of each ontology with the smallest adjusted *P* value are shown per module, restricted to terms reaching Benjamini-Hochberg FDR *<* 0.05; rows are modules and columns are the ontology the term comes from. Point position is fold enrichment on a log axis, point size is the number of module genes with a given term, and color is the BH FDR.

**Figure S14.**
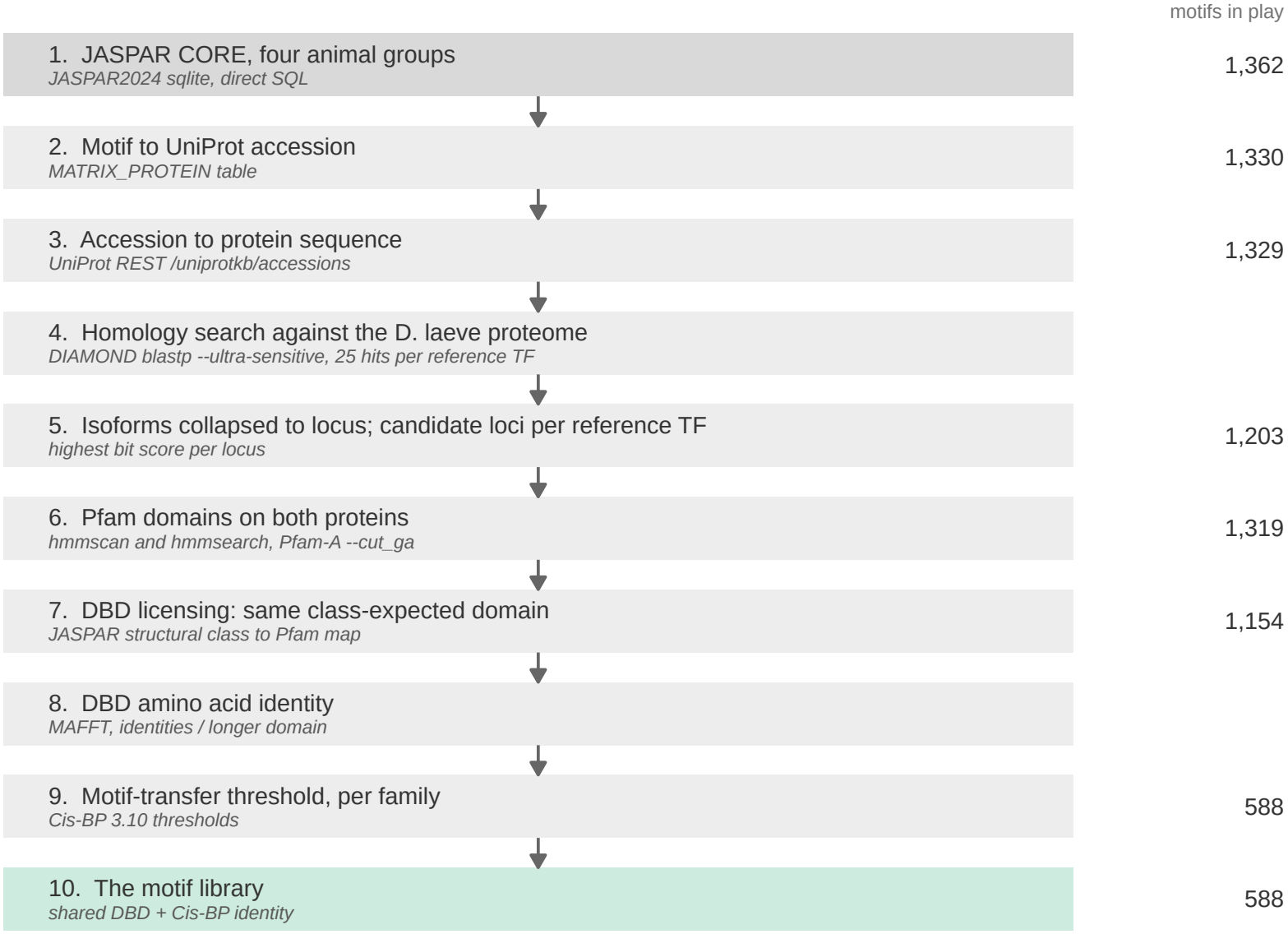
The sequence homology pipeline behind the PWM library. Each JASPAR2024 CORE matrix is linked to its transcription factor’s UniProt sequence, matched to the *D. laeve* proteome by DIAMOND with isoforms collapsed to locus, licensed by the class expected Pfam DNA binding domain on both sides, scored for domain identity against the per family Cis-BP thresholds, and annotated with reciprocal best hits and per family gene trees built on the domain envelope. Of 1,362 matrices, 588 pass the domain and identity gate, mapping to 251 *D. laeve* loci.

**Figure S15.**
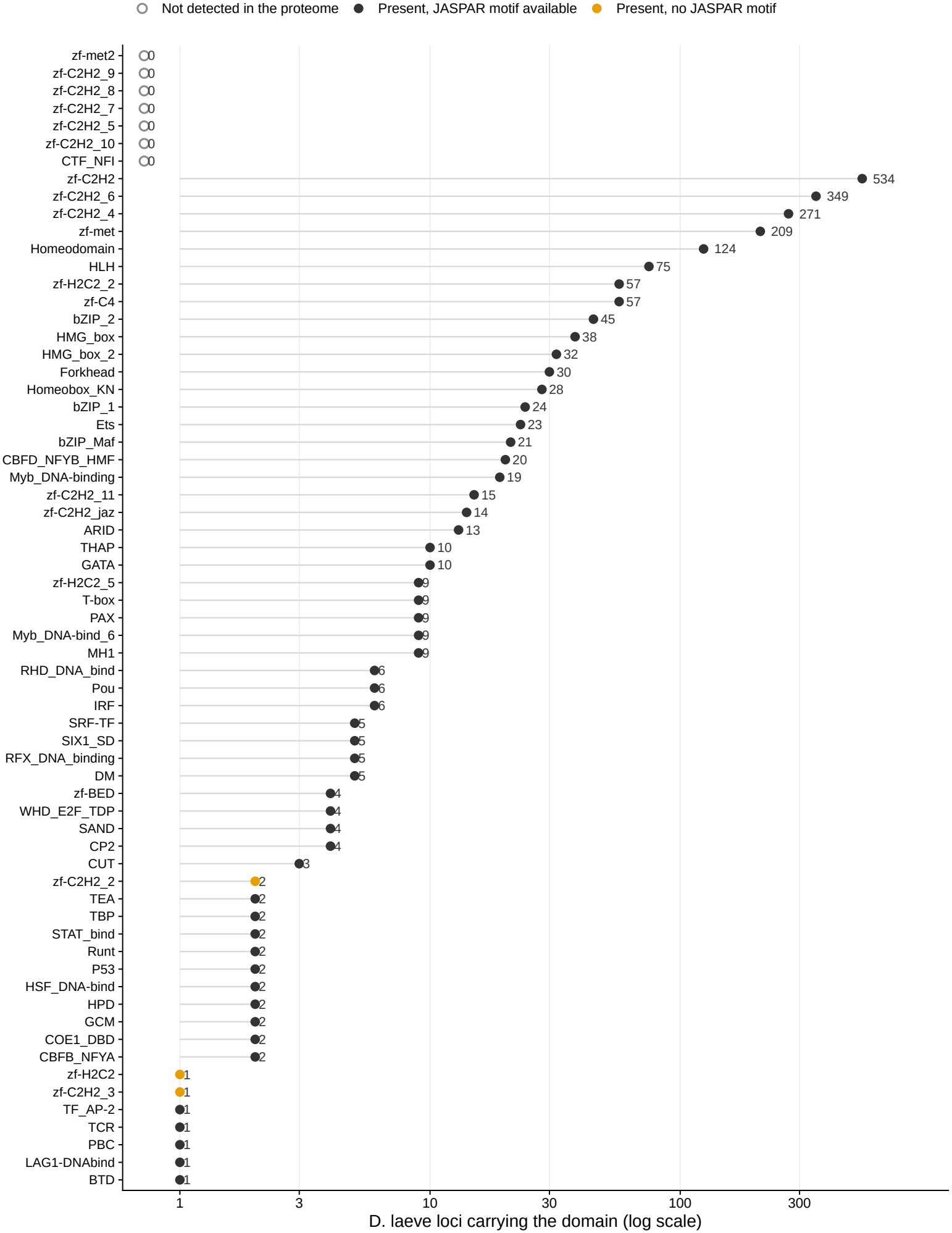
Class expected DNA binding domain families in the *D. laeve* proteome. Presence of each Pfam DNA binding domain family expected by a JASPAR structural class, from hmmsearch over all 85,163 annotated proteins: 58 of the 65 families scanned are present, across 1,107 candidate transcription factor loci. One row per class-expected Pfam DNA binding domain family; counts are loci, not proteins (isoforms collapsed); open circles, family not detected.

**Figure S16.**
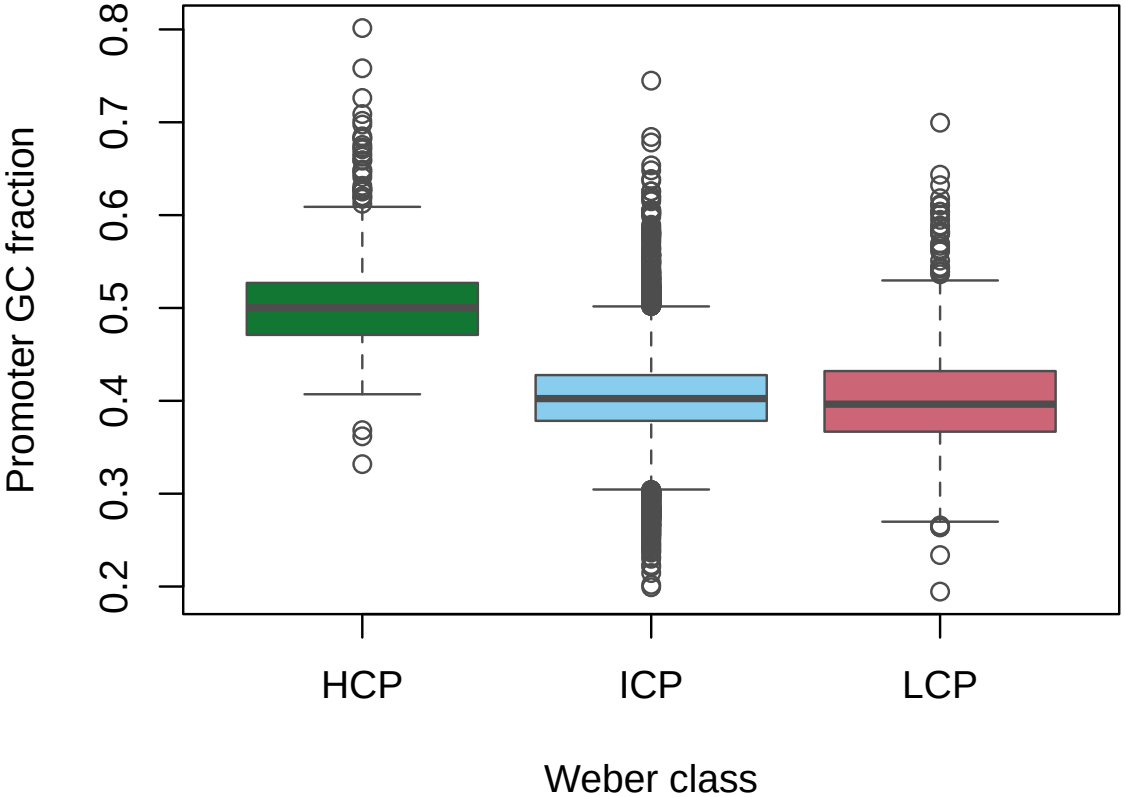
GC content of the promoter Weber classes. Distribution of promoter GC content for the HCP, ICP and LCP classes used in Fig. 5A. The Weber criteria define HCP partly by GC content, so the three bins differ in GC by construction rather than as a result of the motif analysis. Any motif enrichment that tracks GC composition should therefore be interpreted against this panel; the enrichment computation additionally adjusts for CpG and GC content when scoring each bin against the others.

**Figure S17.**
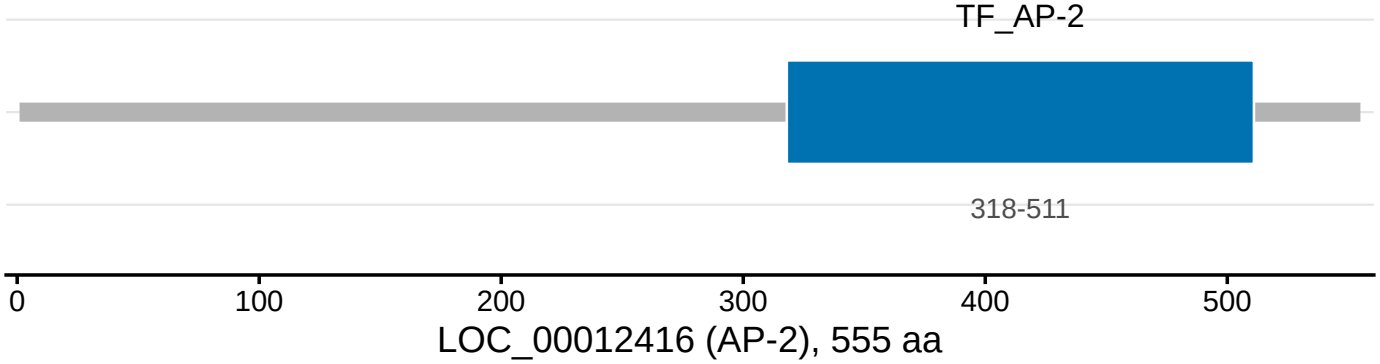
Domain architecture of the single *D. laeve* AP-2 protein. The 555 amino acid protein of LOC_00012416 has one Pfam TF_AP-2 DNA binding domain (residues 318 to 511; hmmscan against Pfam-A at gathering thresholds, independent E value 7.9 *×* 10*^−^*^73^), 74.9% identical to the human TFAP2A domain over the longer sequence, clearing the 70% Cis-BP family threshold used by the motif library.

**Table S1.** Genes with three or more DMRs. *n* is the number of DMRs assigned to the gene and *hyper* the number of those that gained methylation in amputated tail.

| Gene | Locus | *n* | hyper |
|---|---|---|---|
| *Dst* (dystonin) | LOC_00012885 | 4 | 3 |
| *MEGF6* | LOC_00002752 | 4 | 2 |
| lncRNA XLOC_031041U | XLOC_031041U | 4 | 2 |
| *Ssbp3* | LOC_00002875 | 3 | 2 |
| *Atg10* | LOC_00002876 | 3 | 2 |
| *AKAP13* | LOC_00007192 | 3 | 1 |
| *TMX3* | LOC_00010199 | 3 | 1 |
| *PTPRA* | LOC_00013628 | 3 | 3 |
| *GUK1* | LOC_00007355 | 3 | 0 |
| *KLH2* | LOC_00023162 | 3 | 1 |
| unannotated | LOC_00007224 | 3 | 1 |

**Table S2.** Methylation state of protein coding promoters by CpG class. Promoters (1,300 bp upstream to 200 bp downstream of the TSS) were classified as HCP, ICP or LCP by the Weber criteria and called covered when every CpG position used had *≥*5 reads in all four tail libraries; a covered promoter is methylated when its mean *β* exceeds 0.2. The per gene table (class, CpG observed/expected, covered CpGs, mean *β*, methylation state and DESeq2 baseMean) is Data S5.

| Class | Promoters | No coverage | Covered, unmethylated | Covered, methylated | Methylated among covered |
|---|---|---|---|---|---|
| HCP | 919 | 97 | 795 | 27 | 3.3% |
| ICP | 21,382 | 326 | 18,267 | 2,789 | 13.2% |
| LCP | 915 | 64 | 126 | 725 | 85.2% |

**Table S3.** HCP promoters that overlap a differentially methylated region. Of the 919 island like (HCP) promoters, four overlap a DMR from the amputated versus control contrast. Δ*β* is the DMR mean methylation difference (amputated minus control, percentage points); expression columns are the DESeq2 tail contrast (baseMean, log_2_ fold change amputated/control, Benjamini-Hochberg adjusted *P*). None of the four genes is differentially expressed.

| Gene | Locus | DMR (chr:start-end) | Δ*β* (pp) | Direction | baseMean | log<sub>2</sub>FC | adj. *P* |
|---|---|---|---|---|---|---|---|
| *URE* | LOC_00021127 | chr18:38,829,661-38,830,024 | +37.4 | Hyper | 972 | +0.25 | 0.08 |
| *Kctd4* | LOC_00019494 | chr17:812,389-812,741 | −25.7 | Hypo | 297 | −0.04 | 0.82 |
| - | LOC_00014495 | chr20:15,718,162-15,718,246 | +22.4 | Hyper | 799 | −0.29 | 0.10 |
| *SHR2* | LOC_00018735 | chr3:50,042,456-50,042,609 | +20.9 | Hyper | 222 | +0.08 | 0.62 |

**Table S4.** Software, R/Bioconductor packages and databases used in the analysis pipeline. Versions: (s) from sessionInfo() of the R pipeline modules (R 4.4.1, Bioconductor 3.20); (m) as stated in Materials and Methods.

| Tool / database | Version | Purpose in the pipeline | Reference |
|---|---|---|---|
| R | 4.4.1 (s) | Statistical computing environment for all downstream analyses | [1] |
| Bioconductor | 3.20 (s) | Package ecosystem for genomic data structures | [2] |
| FastQC | 0.11.8 (m) | Raw read quality assessment (WGBS) | [3] |
| fastp | 0.23.1 (m) | Adapter and quality trimming of WGBS reads | [4] |
| Bismark | 0.25.1 (m) | Bisulfite read alignment, deduplication and methylation calling | [5] |
| Bowtie 2 | 2.5.4 (m) | Aligner backend for Bismark | [6] |
| bsseq | 1.42.0 (s) | BSseq objects, CpG-level smoothing and coverage handling | [7] |
| DSS | 2.54.0 (s) | DMP and DMR calling (dispersion shrinkage, Wald test) | [8] |
| GenomicRanges | 1.58.0 (s) | Interval arithmetic for genomic features | [9] |
| rtracklayer | 1.66.0 (s) | Import/export of GFF, BED and bigWig files | [10] |
| Biostrings | 2.74.1 (s) | Sequence handling, CpG and dinucleotide counting | [11] |
| data.table | 1.18.4 (s) | Fast tabular data manipulation | [12] |
| MethylSeekR | 1.46.0 (s) | Segmentation of UMRs/LMRs from the pooled tail methylome | [13] |
| ccs (SMRT Link 25.1.0) | 8.3.0 (m) | HiFi circular consensus with kinetics retained (PacBio body wall methylome) | [14] |
| jasmine | 2.4.0 / 26.1.3 (m) | 5mC (and 5mC/5hmC/6mA) calling from HiFi kinetics | [15] |
| pbmm2 | 26.2.99 (m) | minimap2 wrapper for HiFi read alignment | [16] |
| MethBat | 1.1.0 (m) | Per-site 5mC pileups from aligned HiFi reads | [17] |
| eggNOG-mapper | 2.1.13 (m) | Orthology assignment of the methylation toolkit | [18] |
| BLAST+ (tBLASTn) | 2.13.0 (m) | Annotation-free search for DNMT3 in the assembly | [19] |
| HMMER (hmm-scan/hmmsearch) | 3.4 (m) | Profile-HMM domain search for PF00145 and PF17980 | [20] |
| Pfam-A | release 38.2 (m) | Domain profile database used with HMMER | [21] |
| DIAMOND | 2.1.0 (m) | Protein alignment of reference TFs to the proteome (TF homology) | [22] |
| MAFFT | 7.299 (m) | Multiple sequence alignment for DBD-family gene trees | [23] |
| trimAl | 1.2 (m) | Automated alignment trimming (-automated1) | [24] |
| IQ-TREE | 3 (m) | Maximum-likelihood gene trees | [25] |
| ModelFinder | (IQ-TREE 3) (m) | Substitution model selection | [26] |
| UFBoot2 | (IQ-TREE 3) (m) | 1,000 ultrafast bootstrap replicates | [27] |
| Cis-BP | build 3.10 (m) | Per-family DBD identity transfer thresholds | [28] |
| UniProtKB | release 2026_02 (m) | Canonical sequences for JASPAR matrix accessions | [29] |
| STAR | 2.7.11a (m) | RNA-seq read alignment | [30] |
| HTSeq (htseq-count) | 2.0.9 (m) | Gene-level read counting (reverse stranded) | [31] |
| DESeq2 | 1.46.0 (s) | Differential expression, VST, expression deciles | [32] |
| apeglm | 1.28.0 (s) | Shrinkage of log fold changes | [33] |
| EnhancedVolcano | 1.24.0 (s) | Volcano plot of differential expression | [34] |
| WGCNA | 1.74 (s) | Signed weighted gene co-expression network and module detection | [35] |
| JASPAR 2024 (CORE) | 2024 release (m) | Position weight matrices for motif analysis | [36] |
| TFBSTools | 1.44.0 (s) | Matrix retrieval (getMatrixSet) and PWM handling | [37] |
| monaLisa | 1.12.0 (s) | Binned motif enrichment (calcBinnedMotifEnrR) | [38] |
| universalmotif | 1.24.2 (s) | Conversion of JASPAR PWMs to HOMER format | [39] |
| HOMER (findMotif-sGenome.pl) | 5.1 (m) | Independent motif enrichment cross-check | [40] |
| STRING | v12.0 (m) | Ortholog mapping for GO/KEGG term transfer | [41] |
| Gene Ontology | via STRING v12.0 (m) | Functional term source (BP, MF, CC) | [42] |
| KEGG | via STRING v12.0 / local cache (m) | Pathway term source | [43] |
| clusterProfiler | 4.14.6 (s) | Over-representation tests (enricher, enrichGO) | [44] |
| org.Hs.eg.db | 3.20.0 (s) | Human annotation database for the promoter-class control | [45] |

